# Rapid environmental change amplifies the genetic cost of range expansion

**DOI:** 10.64898/2026.12.04.771343

**Authors:** Marco Gargano, Víctor Hugo Muñoz Mora, Francesco Giannelli, Andrea Chiocchio, Daniele Canestrelli, Giorgio Bertorelle, Emiliano Trucchi

## Abstract

Climate change is forcing species to shift their ranges potentially much faster than during natural, e.g. postglacial, expansions, yet how the pace of environmental change affects the genetic cost of range expansion remains largely unexplored. Deleterious mutations accumulate at the advancing front through serial founder events and strong genetic drift, but existing models mostly assume uniform habitats and constant environmental conditions. Here, we combine time-resolved habitat suitability reconstructions with individual-based, spatially explicit forward genomic simulations to investigate how the rate of environmental change shapes genetic load during range expansion. To ensure ecological realism, simulations were parametrized on the life history traits and habitat suitability changes of a temperate amphibian that expanded northward from a southern refugium after the Last Glacial Maximum. We compared a historical scenario, reproducing postglacial environmental change over 12,000 years, with an accelerated scenario in which the same sequence of habitat changes was compressed tenfold, keeping dispersal, life-history and genetic parameters unchanged. In both scenarios, front populations showed lower density and heterozygosity, and higher realized load than core populations, whereas masked load was higher in the core. Under historical change, realized load at the front increased only during expanding phases, proportionally to the distance covered, and declined during non-expanding phases, consistent with a genetic rebound (i.e., reduction in genetic load) through gene flow from the core and more efficient purifying selection. Under the accelerated scenario, range advance was nearly continuous, whereas non-expanding phases were too sporadic to allow for the rebound observed under the historical scenario: realized load rose steadily, occasionally exceeding historical values. Our results indicate that when environmental change is too fast relative to a species’ dispersal capacity, it may erode the opportunities for demographic and genetic recovery, with implications for the persistence and spread of range-shifting species and invasive populations under ongoing climate change.

## 1. Introduction

Climate change is reshaping species distributions worldwide, with populations shifting their ranges predominantly toward the poles or to higher elevations (Parmesan & Yohe, 2003; Lenoir & Svenning, 2015; Rubenstein et al., 2023). Range shifts also occurred in the past, when many species expanded from glacial refugia to recolonize formerly unsuitable areas, (Jezkova et al., 2015; Verry et al., 2022), as temperature rose after the Last Glacial Maximum (LGM, ∼ 20 kya). However, current and projected temperature trends exceed the rate of postglacial warming by about one order of magnitude (Nolan et al., 2018; Osman et al., 2021). At this pace, for several species, dispersal may be insufficient to follow shifting climatic suitability (Chowdhury et al., 2026), and even highly mobile taxa appear to only partially track the geographic displacement of their climatic niches (Cohen & Jetz, 2025). This mismatch between species’ movements and changing climatic conditions has direct implications for persistence. Species that fail to shift, or to withstand environmental change through plasticity or adaptation (Hoffmann & Sgrò, 2011), may face range contractions and population declines, with extinction risks projected to accelerate rapidly as global warming exceeds 1.5 °C relative to preindustrial levels (Urban, 2024). Species that successfully expand their ranges may be forced to colonize new areas much faster than during past expansions, with genetic consequences that are only beginning to be explored (Gilbert et al., 2018).

As populations colonize new areas, the expansion front is repeatedly established by small groups of founders colonizing newly available habitat patches. These serial founder events intensify genetic drift at the front, reducing genetic diversity and the efficacy of purifying selection (Austerlitz et al., 1997; Hallatschek et al. 2007; Excoffier & Ray, 2008). As a result, deleterious mutations can rise in frequency or even reach fixation and spread across the newly colonized range, even after populations grow. The resulting reduction in mean fitness is referred to as genetic load (Haldane, 1957; Bertorelle et al., 2022), and, specifically, as expansion load when it arises from a colonization process (Peischl et al., 2013). Genetic load can be partitioned into a realized component, represented by the proportion of deleterious variation expressed in the current generation and underlying inbreeding depression, and a masked component, hidden in heterozygous state (Bertorelle et al., 2022). Expansion is expected to increase realized load at the front, relative to the core (Henn et al., 2016), with potential consequences for the establishment and persistence of newly colonized populations (Hallatschek et al. 2007; Excoffier & Ray, 2008). The magnitude of these effects depends on how the expansion unfolds in space and time, the number of founders, the density and effective population size of front populations (Edmonds et al., 2004; Klopfstein et al., 2006). When the dispersal capacity of a species exceeds the rate at which new suitable habitat becomes available, populations at the front may have time to grow and to be replenished by gene flow from behind, thereby retaining a larger effective population size and experiencing weaker drift (Peischl et al., 2013). Conversely, when new habitat opens up faster than populations can colonize it, the front is driven by the intrinsic dispersal of the species, with few founders settling low-density areas and high growth rates, intensifying drift (Excoffier & Ray, 2008; Peischl et al., 2013). The rate of environmental change, in interaction with the dispersal capacity of a species, may therefore determine how much expansion load accumulates at the range front, potentially slowing down the expansion itself (Peischl et al., 2015).

Despite substantial theoretical progress, the interplay between expansion dynamics and genetic load has rarely been explored in ecologically realistic scenarios. Existing models have progressively incorporated key demographic and genetic processes, including population growth, dispersal capacity, selection and recombination (Goodsman et al. 2014; Peischl et al., 2013, Peischl et al., 2015), but, with few exceptions (Gilbert et al., 2017), they have largely considered idealized landscapes, in which populations expand into uniform, empty habitat under constant environmental conditions. However, real range expansions unfold across heterogeneous landscapes in which habitat suitability varies in space and time, while processes of extinction and recolonization, local variation in population density, and species-specific life-history traits can all influence demographic dynamics and the efficacy of selection. These processes may interact to determine the distribution of deleterious mutations across the range, yet how the pace of environmental change through time affects the pattern of expansion, and thereby the accumulation of deleterious mutations, remains largely unexplored.

Here, to address this gap, we developed an ecologically informed simulation framework, exploring the evolutionary consequences of range expansion across changing, spatially heterogeneous landscapes. The simulations were parametrized using the life-history traits and habitat preferences of the Apennine yellow-bellied toad (*Bombina pachypus*), a species endemic to the Italian peninsula, where it is thought to have expanded northward from a southern glacial refugium after the LGM (Canestrelli et al., 2006; Chiocchio et al., 2024). Habitat suitability was reconstructed over 12,000 years, and two scenarios that differ only in the rate of environmental change were compared: a historical scenario following post-glacial range expansion, and an accelerated scenario in which the same sequence of change is compressed ten times. Our aim is to understand *(i)* whether realized and masked load differ between established core populations and the expanding front; *(ii)* how variation in realized load relates to the expansion dynamics produced by the change in habitat suitability; *(iii)* how accelerating environmental change comparable to that imposed by current warming can alter these patterns. The accelerated scenario is meant to isolate the effect of the rate of change, with implications for species shifting their ranges under ongoing global warming.

## 2. Methods

### 2.1 Habitat suitability model

To provide an ecologically realistic environmental context for simulating the range expansion, we generated spatially explicit maps representing post-glacial changes in habitat suitability for *B. pachypus*. To this end, we adapted the species distribution modelling framework developed by Chiocchio et al. (2024) for the species (see Supplementary Methods for details). The model was refitted using CHELSA bioclimatic variables (Karger et al., 2017), which provide higher temporal resolution than the climatic data used in the original framework. Following the original modelling approach, we retained seven bioclimatic predictors after variance inflation factor filtering (VIF < 5) and constructed an ensemble of five algorithms weighted on the Area Under the receiver operating characteristic Curve (AUC) computed to assess models’ performance. Past climatic conditions were obtained from CHELSA-TraCE21k (Karger et al., 2023), and suitability was projected at 1,000-year intervals from 12,000 years before present to the present, using climate layers averaged over a ± 1,000-year window centered on each focal time. The resulting maps had a spatial resolution of 696 x 696 m (see Supplementary Methods for details), with each pixel representing a square cell of approximately 0.5 km^2^.

### 2.2 Simulation framework

We performed simulations using a spatially continuous model implemented in SLiM v4.3 (Haller & Messer, 2023). The model followed a non-Wright-Fisher framework, with overlapping generations, separate sexes and continuous two-dimensional space. Each simulation cycle represented one year, so that individual ages and demographic processes were modelled on an annual timescale. For each individual, a 10 Mb genome was simulated, divided into a neutral region and a region under selection of 5 Mb each. Each region consisted of 2,500 genomic elements of 2,000 bp each. In the neutral region, only neutral mutations were allowed to accumulate, whereas in the region under selection, neutral and deleterious mutations accumulated at a ratio of 1:2.31, respectively (Huber et al., 2017; Kim et al., 2017). A mutation rate of 1 × 10⁻⁸ per site per generation was assumed. Recombination was modelled between adjacent genomic elements within each region at a rate of 1 × 10⁻³, while within each genomic element the recombination rate was set to 1 × 10⁻⁸, consistent with previous studies (Kyriazis et al., 2021; Femerling et al., 2023). Selection coefficients (*s*) of deleterious mutation were drawn from a gamma distribution (mean = -0.05, shape = 0.5; Kardos et al., 2021). Dominance coefficients (*h*) were assigned assuming a negative relationship between *h* and *s,* whereby more strongly deleterious mutations are more recessive (Kardos et al., 2021). Since SLiM assigns a single dominance coefficient to each mutation type, we simulated thousands of deleterious mutations, each with an *s* value and the associated *h* derived from the *h-s* relationship.

Life-history traits approximated the biology of *B. pachypus* and included a maximum lifespan of 12 years, a number of offspring per individual per generation drawn from a Poisson distribution (λ = 5), and dispersal modeled by assigning offspring spatial coordinates from a normal distribution centered on the maternal position and a standard deviation of 1.6 map units (ca. 1 km). Habitat suitability maps were imported into SLiM as grayscale images (1,322 x 1,437 pixels), rescaled to suitability values from 0 to 1. The simulations began with a burn-in period of 60,000 years, used to bring the ancestral population to mutation-drift equilibrium. During this phase, the population was restricted to the area corresponding to present-day Calabria, which is known to have acted as a glacial refugium for the species (Chiocchio et al., 2024). Population size was regulated by imposing a carrying capacity of 10,000 individuals during the burn-in period. After burn-in, no global carrying capacity was enforced, allowing demographic self-regulation driven by habitat suitability. The interaction between individuals and habitat suitability was modelled by creating “nodes” (pixels where individuals can move, reproduce, and survive based on a suitability value), according to the approach described in Champer et al. (2024). After verifying that individuals could not settle in low habitat suitability pixels, we generated a mask of nodes using only pixels with habitat suitability values of 0.6 or higher to reduce computation time.

### 2.3 Simulated scenarios

We simulated two scenarios that differ only in the rate at which habitat suitability changed through time, keeping all genomic and life-history parameters constant. In both scenarios, 20 independent replicates were run to account for the stochasticity of the simulations. In the historical scenario, habitat suitability maps were updated sequentially every 1,000 years to reproduce post-glacial environmental change over 12,000 years. In the accelerated scenario, the same sequence of environmental changes was compressed into 1,200 years, with maps updated every 100 years, representing a tenfold increase in the rate of environmental change.

For each replicate, 10,000 individuals were sampled every 100 years in the historical scenario and every 10 years in the accelerated scenario. For each sampled population, we calculated individual heterozygosity and individual realized and masked load following Bertorelle et al. (2022).

### 2.4 Demographic and genetic summaries

To characterize range expansion and its genetic consequences, we analyzed population density, heterozygosity, realized load and masked load over time, distinguishing between core and front populations. At each sampling time, individuals were classified dynamically according to their Euclidean distance from the glacial refugium (Figure S1). Core populations comprised individuals at or below the 5^th^ percentile of the distance distribution, whereas front populations comprised individuals at or above the 95^th^ percentile. This relative definition allowed the spatial location of core and front populations to change as the range expanded.

For each replicate and sampling time, we calculated the mean values of the demographic and genetic metrics separately for core and front populations, together with the maximum distance reached from the refugium as a proxy of the extent of the expansion process. Temporal summaries were grouped into twelve consecutive time bins to characterize changes throughout each scenario. For each time bin, population density was also calculated as the number of sampled individuals per occupied cell.

We compared demographic and genetic metrics between core and front populations within each time bin using linear models, with population group as predictor and the z-scaled variable of interest as response. We also compared maximum expansion distances between scenarios across corresponding time bins, matched by their temporal order.

### 2.5 Expansion dynamics and genetic load

#### 2.5.1 Calculation of lags and classification of expansion phases

To investigate the temporal relationship between range expansion and realized load, we calculated changes between consecutive sampled time points within each replicate. Spatial lag was defined as the change in the maximum distance from the refugium, whereas realized load lag was defined as the change in mean realized load (Figure 1; see also Supplementary methods). Load lags were calculated independently for core and front populations, while spatial lag referred to the global population and did not differ between core and front.

**Figure 1.**
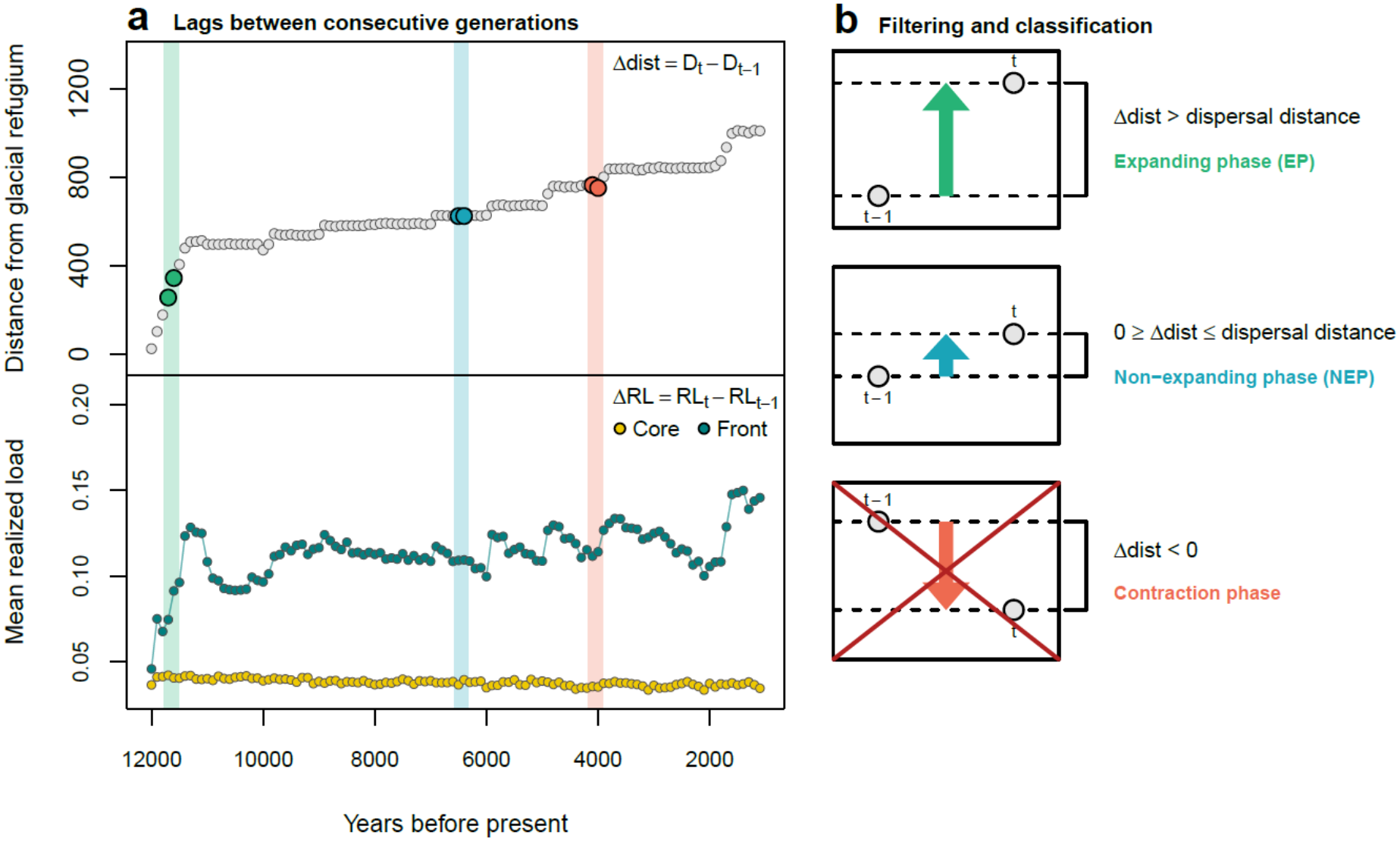
Calculation and classification of spatial and realized load lags. Schematic representation of the procedure used to quantify temporal changes in range expansion and realized load between sampling time points. (a) Lags between consecutive generations: spatial lag is calculated as the difference in maximum distance from the glacial refugium between consecutive sampled generations, whereas realized load lag is calculated as the corresponding difference in mean realized load. Load lags are computed independently for core and front populations. (b) Filtering and classification: while generation-to-generation intervals with negative spatial lag representing contraction phases are discarded, the remaining intervals are classified as non-expanding phases (spatial lag ≤ 1.6 map units) or expanding phases (spatial lag > 1.6 map units).

We excluded intervals with negative spatial lag, which indicate range contraction rather than forward expansion (see Supplementary methods for details). Retained intervals were classified as non-expanding when spatial lag was ≤ 1.6 map units and expanding when it exceeded 1.6 map units (Figure 1). This threshold corresponds to the dispersal standard deviation implemented in the simulations and distinguishes limited local diffusion from intervals of net range expansion. For each scenario, we calculated the proportion of retained intervals assigned to each phase to quantify their relative contribution in the simulated dynamics.

#### 2.5.2 Statistical analyses

To test whether realized load lag differed between expanding and non-expanding phases, we fitted linear models separately for each scenario and population group (core and front). Realized load lag was set as response variable, while expansion phase identity was set as a fixed effect. Linear mixed-effects models including replicate identity as a random intercept returned singular fits and yielded fixed-effect estimated equivalent to those of the simple linear models and we therefore retained the latter (see Supplementary Methods).

We further tested whether the magnitude of spatial advancement was associated with changes in realized load by fitting separate linear models relating spatial lag to realized load lag within expanding and non-expanding phases, independently for core and front populations. All analyses were performed in R (version 4.6.0; R Core Team, 2026) using RStudio version 2026.4.0.526 (R Studio Team, 2026).

## 3. Results

### 3.1 Ecological and genetic patterns during range expansion

Under the historical scenario, simulated populations expanded northward from the southern refugium as habitat suitability changed through time (Figure 2a; Figure 3a; Figure S2; Figure S3). By the end of the simulation, the resulting distribution broadly resembled the present-day distribution of our reference species (Figure S4), supporting the ecological realism of the simulated expansion.

**Figure 2.**
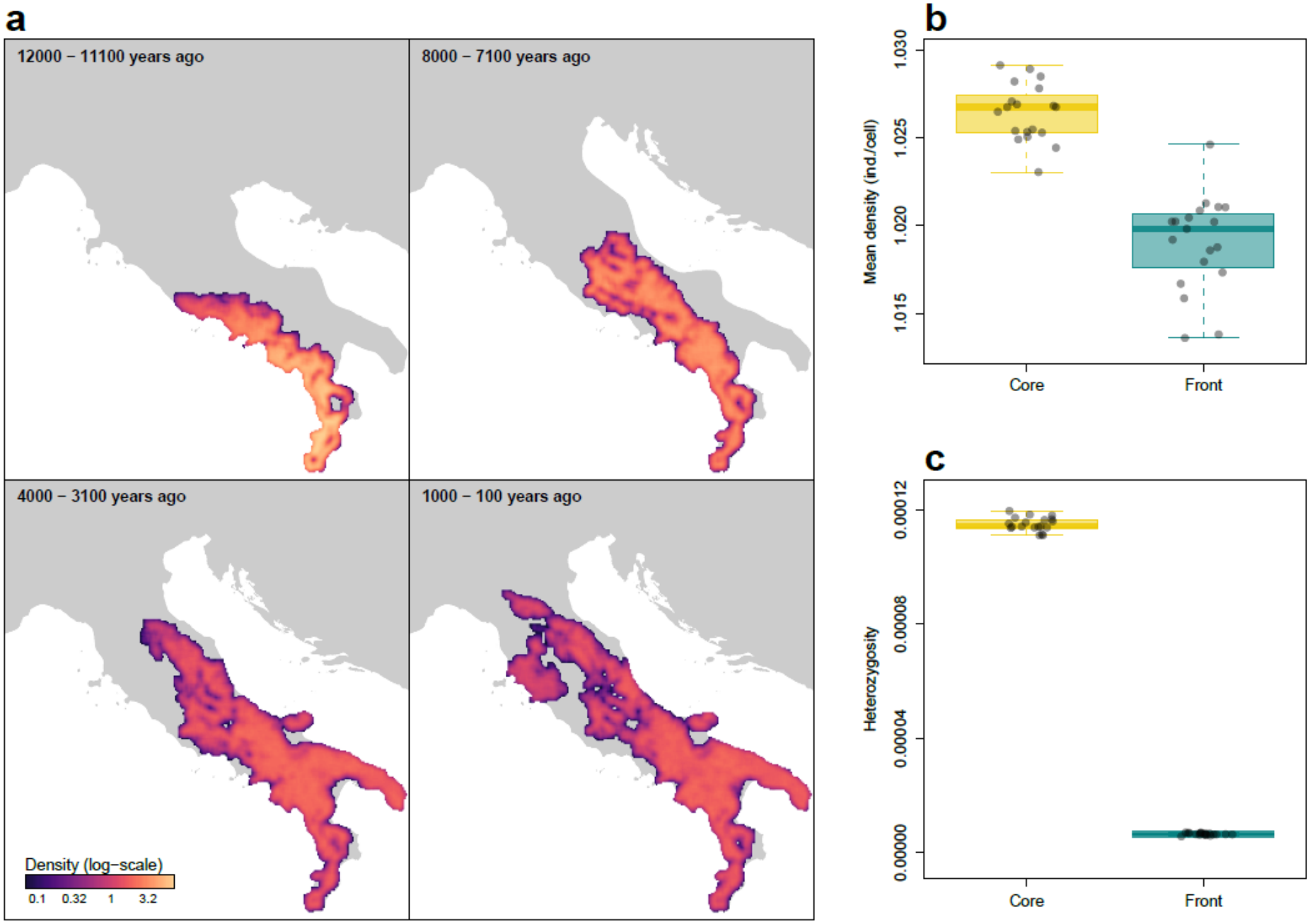
Temporal variation of population density and heterozygosity under the historical scenario. (a) Spatial distribution of simulated individuals during four time windows (12,000-11,100; 8,000-7,100; 4,000-3,100; 1,000-100 years before present). Colors represent population density on a logarithmic scale for a single representative replicate. (b) Distribution of mean population density in core (gold) and front (teal) populations during the final time window (1,000-100 years before present). (c) Distribution of heterozygosity in core and front populations during the same time window. Each black dot represents a single replicate.

**Figure 3.**
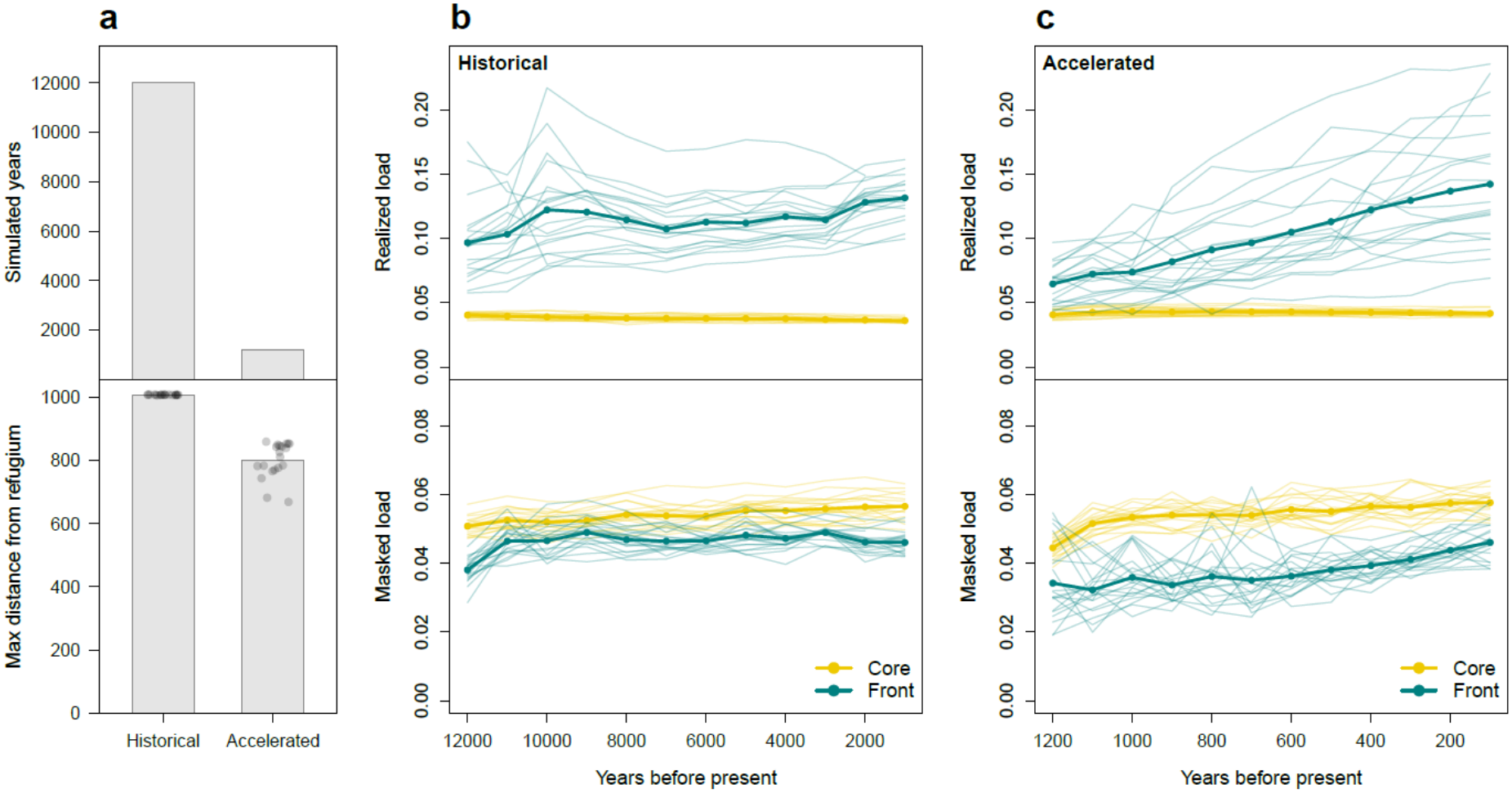
Temporal dynamics of realized and masked load under the historical and accelerated scenarios. (a) The upper plot shows the total simulated time, in years, for the historical and accelerated scenarios, illustrating the different timescales over which genetic load accumulated. The lower plot shows the maximum distance from the glacial refugium reached by simulated populations in the historical and accelerated scenarios, showing the mean across replicates as bars and individual replicate values as black points. (b) Temporal trajectories of realized load and masked load under the historical scenario for core (gold) and front (teal) populations. (c) Corresponding trajectories under the accelerated scenario. In panels (b) and (c), shaded lines represent individual simulation replicates, while bold lines and points indicate mean values across replicate at each time step.

The expansion also produced the demographic and genetic patterns predicted under consecutive colonization events. Population density was lower at the range front than in the core throughout the simulation (Figure 2b; Figure S5). Heterozygosity was consistently higher in core populations, with clear differences between core and front at the end of the simulation (Figure 2c; Figure S6). Accordingly, realized load in the core remained low and nearly constant, whereas at the front it was higher, more variable among replicates, and increased slightly towards the end of the expansion (Figure 3b; Figure S7). Masked load remained broadly stable over time and was generally higher at the core (Figure 3b; Figure S8).

### 3.2 Effects of accelerated environmental change

Compressing the same sequence of environmental change from 12,000 to 1,200 years slightly reduced the maximum distance reached from the refugium (Figure 3a; Figure S9; Figure S10), while core-front differences in density and heterozygosity remained consistent (Figure S11; Figure S12; Figure S13). According to the historical scenario, realized load in the core remained relatively stable under the accelerated scenario (Figure 3c). However, in the latter, realized load increased more steeply at the front and varied substantially among replicates (Figure 3c; Figure S14), with some values exceeding those observed under the historical scenario (Figure 3c), despite covering a tenfold shorter time span (Figure 3a). The spatial pattern of masked load was also consistent with the historical scenario, remaining higher in the core (Figure 3b-c). However, masked load at the front increased over time (Figure 3c; Figure S15).

### 3.3 Range expansion dynamics and realized load change

To link changes in genetic load to the advance of the front, we classified each sampling interval as expanding or non-expanding phase (Figure 1) and investigated changes in the realized load lag (i.e., the change in mean realized load between consecutive sampled populations). Positive values indicate that realized load increased, and negative values that it decreased. The two phases were unevenly represented across scenarios (Figure 4; Figure S16). Under the historical scenario, the two phases remained relatively balanced, although with a moderate excess of expanding phases (mean proportions = 0.645 vs 0.355). Under the accelerated scenario, the difference was much more marked, with expanding phases dominating (mean proportion = 0.963) and non-expanding phases being rare (mean proportion = 0.037).

**Figure 4.**
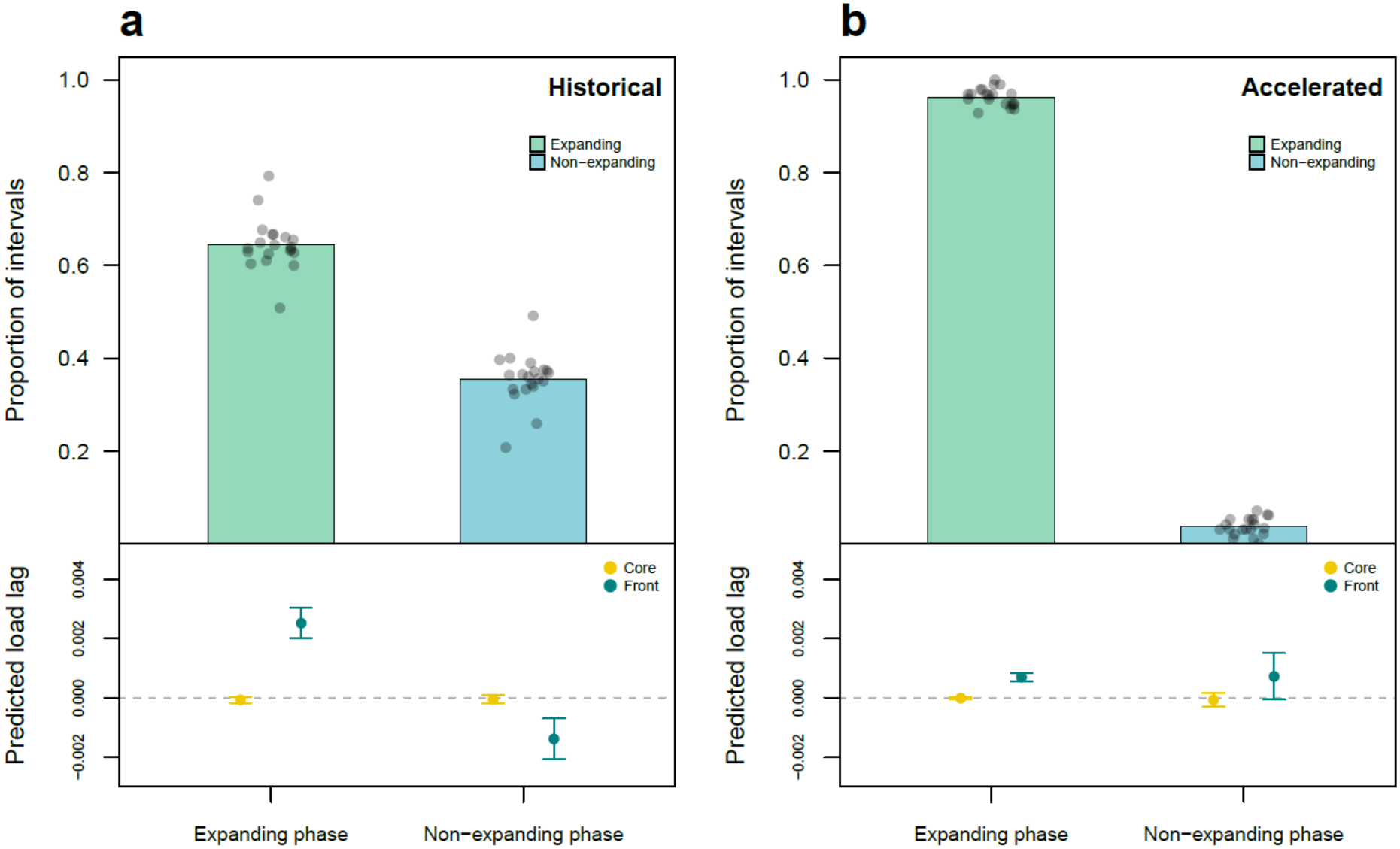
Effect of expansion dynamics on mean realized load. Panels (a) and (b) refer to the historical and accelerated scenarios, respectively. Upper plots show the proportion of retained sampling intervals classified as expanding (light green) or non-expanding (light blue) phases. Bars show the mean proportion across replicates, and points show the values of individual replicates. Lower plots show the predicted mean realized load lag for core (gold) and front (teal) populations in each phase. Points indicate predicted means and error bars show 95% confidence intervals. Dashed line marks zero (no change in realized load). Intervals not overlapping zero indicate a directional change in realized load during the specific phase.

Under the historical scenario, front populations showed a clear dependence on phase (β = 3.91x10^-3^; p < 0.001; Table S1). Mean realized load lag was consistently positive during expanding phases (Figure 4a; Table S2), indicating an increase in realized load when the front advanced, and negative during non-expanding phases (Figure 4a; Table S2), indicating a decrease when the population expansion stalled. In core populations, mean realized load lags were close to zero and did not differ between phases (Table S2), providing no evidence that the range expansion affected load in the core (Figure 4a; Table S1).

Under the accelerated scenario, no phase effect was detected in either population (Figure 4b; Table S1). At the front, the mean realized load lag was positive in both phases, although the non-expanding value was only marginally different from zero in the model (Figure 4b; Table S2). Realized load at the front therefore tended to increase regardless of phase. Core populations again showed mean realized load lags close to zero in both phases (Figure 4b; Table S2).

Under the historical scenario, the amount of load change depended on how far the front advanced, but only at the front and only during expanding phases: the farther the front advanced between two sampling points (i.e. spatial lag), the larger the increase in realized load (β = 2.09x10^-4^, p < 0.001; Table S3). During non-expanding phases load lag at the front was unrelated to spatial lag but remained consistently negative (β = -1.03x10^-3^, p = 0.004; Table S4). In core populations, spatial lag was not associated with realized load lag in either phase (Table S3; Table S4). Under the accelerated scenario, the effect of spatial lag on realized load lag was not significant in either phase or population, (Table S3; Table S4), yet load lag remained significantly positive at the front during expanding phases (β = 9.29x10^-4^, p < 0.001; Table S3), consistent with a cumulative build-up through small, nearly continuous advances.

## 4. Discussion

In this study, we demonstrated that the pace of environmental change can strongly affect the genetic cost of range expansion in natural populations. In our simulation framework, under a historical rate of change, the expansion process alternated between advancing and stalling, with load accumulating during advances and declining during stationary phases (Figure 4a). When the same sequence of habitat suitability maps was compressed ten times, the stationary phases nearly vanished and load kept accumulating (Figure 4b), beyond historical levels in some replicates despite the much shorter time span (Figure 3). Fast environmental change far exceeding the species dispersal capacity may therefore erode the opportunities for genetic rebound, with potential consequences for the colonization process itself (Peischl et al., 2015). By combining empirically derived, time-resolved habitat suitability with individual-based genomic simulations, this framework allows the dynamics of genetic load, dispersal and colonization to emerge from the interplay of landscape change, demography and selection, providing a reliable baseline for interpreting range shifts under contemporary climate change.

Expansion load has been deeply explored through simulations, which identified demography and dispersal as its main drivers (Edmonds et al, 2004; Excoffier & Ray, 2008). Deme size, growth rate and migration modulate how deleterious mutations surf and accumulate at the front (Klopfstein et al., 2006; Peischl et al., 2013, Peischl et al., 2015), and the form of dispersal (*sensu* Ibrahim et al., 1996) affect how an expansion proceeds and the spatial genetic structure it leaves behind. Our framework extends these models by integrating the spatio-temporal heterogeneity of the landscape into the simulations, and the results obtained largely support theoretical expectations. The stronger accumulation of load at the front (Figure 3b; Figure 4a) is the signature expected from serial founder events and strong drift at the leading edge (Edmonds et al. 2004; Peischl et al., 2013) and its dependence on the extent of spatial advance (Table S3) is consistent with predictions that rapid range shifts can exacerbate genetic drift, promoting the accumulation of deleterious mutations (Peter & Slatkin, 2015; Gilbert et al., 2018). Moreover, the decline of load during stationary phases fits with slower advance making selection at the front more efficient (Peischl et al. 2015), and with preserved connectivity to the core mitigating load through gene flow from rear populations (Gilbert et al., 2017; Urquhart-Cronish et al., 2024). In addition, we observed an even higher realized load in the front populations of the accelerated scenario (Figure 4b), which aligns with theoretical expectations suggesting that a faster advance should strengthen drift at the low densities of the front (Edmonds et al. 2004) and leave less time for migrants and selection to act against the accumulation of deleterious mutations.

Two results were less straightforward. First, the phase dependence observed under the historical change was lost under the accelerated change. This is likely explained by the rarity of non-expanding phases in this scenario, occurring within a sequence dominated by expansion, limiting opportunities for genetic rebound (Figure 4b). Gene flow can mitigate expansion load, but fitness recovery through migration from the bulk of the population is usually slow (Foutel-Rodier & Etheridge, 2020), so brief non-expanding phases may not have allowed a detectable reduction in load. Likewise, under nearly continuous expansion, repeated small advances may generate a cumulative effect of genetic drift across successive steps, potentially weakening the relationship between the magnitude of spatial advance in individual intervals and realized load. Second, together with realized load, masked load also increased at the front through generations under the accelerated scenario (Figure 3c). Expansion can convert masked load into realized load while exposing it to purging (Bertorelle et al., 2022), which may explain why masked load remained stable and below core levels under historical change (Figure 3b). The concurrent rise of both components under accelerated change would therefore point to an increase in the overall burden of deleterious mutations at the front rather than a redistribution of masked into realized load. This pattern may reflect the limited cumulative impact of purging, which, although potentially started early during the expansion as increased homozygosity exposes recessive deleterious variants to selection may require multiple generations to substantially reduce mutation burden (Foote et al., 2025).

Assuming that species’ dispersal capacities are relatively slow to evolve, rapid environmental change may outpace populations’ ability to track geographical displacement of suitable climatic conditions, potentially increasing extinction risk (Loarie et al., 2009; Liu et al., 2020). Since load at the front can slow the expansion process (Hagan et al., 2024) and contribute to restricting species distributions (Willi et al., 2018), faster environmental change could reduce occasions to track suitable habitat by promoting the accumulation of deleterious mutations.

The loss of genetic variation that accompanies colonization may further limit adaptive alternatives, as climatic niches shifts are more frequent where species retain a relatively higher diversity (Yu et al., 2026). Together, these processes could leave populations unable to remain within their climatic niche when spatial shifts are insufficient. Our results show that the temporal appearance and disappearance of suitable habitat may influence the pulses, accelerations and decelerations that characterize range expansions in natural populations (Haubrock et al., 2026), suggesting that the rate of environmental change may act as a modulator of expansion load, indirectly affecting the populations’ shifting potential.

Beyond its specific results, the simulation framework reproduced realistic features of range expansion (Figure 2), which supports its application to other systems. Under the historical scenario, the simulated expansion recovered the broad geographic extent of the species’ current range (Figure S3; Figure S4), and simulated populations also showed the genetic signatures expected under serial colonization, with lower heterozygosity at the expansion front (Graciá et al., 2013; Trucchi et al, 2016; Domínguez et al., 2023), and overall heterozygosity values compatible with those reported for vertebrates experiencing strong demographic constraints (Gabrielli et al., 2026). Since habitat suitability maps and life-history parameters are modular inputs, the same approach could be adapted to investigate other expanding processes in which the availability of suitable habitat changes heterogeneously across geographical and temporal space. In invasive species, for example, these spatially explicit simulations could help reconstruct alternative invasion histories and assess how the timing and rate of expansion affect genetic diversity and the accumulation of deleterious variation, potentially helping to evaluate whether genetic costs are likely to constrain further spread. Beyond the simulation framework itself, the lag analysis developed here to investigate the relationship between spatial advancement and changes in realized load (Figure 1) could also be applied to empirical systems. This is becoming increasingly feasible as ancient DNA and historical museum specimens (Kim et al., 2023; Benham & Bowie, 2023), together with increasingly detailed reconstructions of past climatic conditions (Barreto et al., 2023; Karger et al., 2023), provide new opportunities to track changes in genetic variation alongside past range dynamics.

Like any simulation-based approach, our framework involves some simplifying assumptions that should be considered when interpreting its results and assessing their applicability to natural populations. First, habitat suitability was reconstructed as a sequence of discrete maps (Figure S2), which introduced discontinuities and contributed to the stepwise pattern of expansion. Rather than relying on single paleoclimatic reconstructions at the finest available temporal resolution (i.e., 100 years; Karger et al., 2023), which could introduce unrealistic fluctuations reflecting the uncertainties and limitations of individual reconstructions, we decided to use a sequence of averaged maps to represent broader changes in climatic conditions over time, providing a reasonable balance between temporal detail and environmental information reliability. Although the duration and proportion of expanding and non-expanding phases may depend partly on the temporal resolution of the reconstruction, this limitation is unlikely to explain the differences between scenarios. The historical and the accelerated scenarios share the same sequence of maps, and hence the same discontinuities, and differ only in the time available between successive updates relative to the species dispersal capacity. Second, dispersal was kept constant across scenarios to isolate the effect of environmental change. Dispersal is nonetheless expected to interact with the rate of environmental change to affect the accumulation of deleterious mutations, influencing how quickly the front can occupy newly suitable habitat (Edmonds et al., 2004), and determining the connectivity with core that allows gene flow to counter drift at the front (Peischl et al., 2013). Exploring a broader range of dispersal rates in this heterogeneous spatially-explicit framework would be a valuable next step to determine whether and how dispersal can mitigate the genetic costs of rapid range expansions.

Additionally, although the simulations were informed by the ecology and life-history traits of *B. pachypus*, the framework was not directly validated against empirical genomic data for the species. Without such data it remains unclear whether the magnitude and temporal dynamics of realized and masked load reflect those of natural populations. Future work integrating genomic data could provide an opportunity to evaluate model predictions and refine the genetic parameters.

Overall, this study identifies the pace of environmental change as an important and so far little explored determinant of the genetic cost of range expansion. When environmental change is rapid, opportunities for demographic and genetic recovery may be reduced, potentially leading to a more persistent accumulation of genetic load at the range front. By combining spatially explicit simulations with a statistical framework, this study provides an approach that can be transferred to other systems and, combined with genomic data, evaluated against natural populations, providing crucial information to anticipate the fate of species tracking a changing climate and to manage biological invasions.

## Acknowledgements

We thank Prof. Hernán E. Morales (Center for Evolutionary Hologenomics, GLOBE Institute, University of Copenhagen, Denmark) for his help in setting the selection and dominance coefficient values used in the simulations. Landscape modeling and SLiM simulations were performed on the HPC clusters of the Department of Life and Environmental Sciences (“HappyComputingDiSVA”), Marche Polytechnic University, and of the Department of Life Sciences and Biotechnology, University of Ferrara.

