## Supplementary Material for "Rapid environmental change amplifies the genetic cost of range expansion"


Marco Gargano[1,✉], Víctor Hugo Muñoz Mora[2], Francesco Giannelli[1,3,4], Andrea Chiocchio[5], Daniele Canestrelli[5], Giorgio Bertorelle[2,*,✉], Emiliano Trucchi[1,*,✉]

[1]Department of Life and Environmental Sciences, Marche Polytechnic University, Ancona, Italy

[2]Department of Life Sciences and Biotechnology, University of Ferrara, Ferrara, Italy

[3]Human Evolution Program, Department of Organismal Biology, Evolutionary Biology Centre, Uppsala University, Uppsala, Sweden

[4]Center for the Human Past, Department of Organismal Biology, Uppsala University, Uppsala, Sweden

[5]Department of Ecological and Biological Science, Tuscia University, Viterbo, Italy

* These authors jointly supervised this work and share senior authorship

✉ Corresponding authors:

Marco Gargano:
Department of Life and Environmental Sciences, Marche Polytechnic University, Via Brecce Bianche - 60131, Ancona, Italy - Email: m.gargano@univpm.it

Giorgio Bertorelle:
Department of Life Sciences and Biotechnology, University of Ferrara, Via Luigi Borsari 46 – 44121, Ferrara, Italy - Email: ggb@unife.it

Emiliano Trucchi:
Department of Life and Environmental Sciences, Marche Polytechnic University, Via Brecce Bianche - 60131, Ancona, Italy - Email: e.trucchi@staff.univpm.it

### Supplementary methods

#### 1. Reconstructing a temporally explicit habitat suitability landscape

To incorporate spatially and temporally explicit environmental heterogeneity into forward-time simulations performed in SLiM v.4.3 (Haller & Messer, 2023), we reconstructed a series of habitat suitability maps describing changes in environmental suitability for *Bombina pachypus* from the beginning of the Holocene to the present. The overall modelling framework follows the Species Distribution Modelling (SDM) approach developed by Chiocchio et al. (2024). Here we describe the specific adaptations and extensions of the original modelling framework implemented to meet the temporal and spatial requirements of our simulations.

The original SDM for *B. pachypus* was calibrated using WorldClim bioclimatic variables (Hijmans et al., 2005). However, WorldClim provides palaeoclimatic reconstructions only for a limited number of discrete time steps (i.e. Last Glacial Maximum and Mid-Holocene), which is insufficient for simulations requiring continuous environmental change at a fine resolution. To overcome this limitation, we refitted the SDM using bioclimatic variables from the CHELSA dataset (Karger et al., 2017), which offers high spatial resolution and temporally explicit reconstructions through time.

Model calibration closely followed the procedure described in Chiocchio et al. (2024). We used the same occurrence datasets, background points, calibration areas, modelling algorithms, and ensemble forecasting framework. Since a different climatic data source was adopted, variable selection was repeated. Variance Inflation Factors (VIF) were calculated on the full set of 19 CHELSA bioclimatic variables under current conditions, retaining only variables with VIF $< 5$. This procedure resulted in the selection of seven variables: bio 03 (isothermality), bio 04 (temperature seasonality), bio 05 (maximum temperature of the warmest month), bio 08 (mean temperature of the wettest quarter), bio 15 (precipitation seasonality), bio 18 (precipitation of the warmest quarter), and bio 19 (precipitation of the coldest quarter). Three of these variables overlapped with those used in the original WorldClim-based model (Chiocchio et al., 2024).

All raster layers were resampled to square cells with a spatial resolution of 696 m, corresponding to the highest achievable resolution for Italy after enforcing square-grid constraints required by the modelling framework. Ensemble SDMs were generated using the same five algorithms adopted by Chiocchio et al. (2024), and individual models were weighted according to their AUC values to produce final ensemble predictions.

Past climatic conditions were reconstructed using the CHELSA-TraCE21k dataset, which provides transient palaeoclimatic reconstructions at 100-year temporal resolution and *ca.* 1 km spatial resolution from the Last Glacial Maximum to the present (Karger et al., 2023). Habitat suitability predictions were generated at 1,000-year intervals from 12,000 years ago to the present. To reduce stochastic variability and abrupt changes between consecutive time steps, each suitability map was based on a temporal window of ±1,000 years centered on the focal time point. For each bioclimatic variable, raster values were averaged across all available CHELSA layers within the corresponding temporal window prior to projection. This temporal smoothing approach allows us to obtain suitability estimates that are more representative of the climatic conditions experienced by the species over time and ensures gradual environmental change between successive maps used in the simulations.

The resulting output consists of a time series of spatially explicit habitat suitability maps, each corresponding to a distinct millennial time step, and directly integrated into the simulation framework to regulate individual survival and population density.

#### 2. Statistical analyses of expansion dynamics and realized load

To quantify how the dynamics of post-glacial range expansion influenced the accumulation of deleterious mutations in *B. pachypus*, we analyzed temporal changes in population-level realized load in relation to the spatial advancement of the expansion front.

For each of the 20 simulation replicates, 10,000 individuals were sampled every 100 years. Individual realized load and masked load were recorded. We restricted the analyses to the interval between 11,000 and 1,000 years before present, in order to exclude the first 1,000 years following burn-in, when the population was still stabilizing after release from the refugium, and the last 1,000 years, during which a deep range contraction occurred, potentially inflating model results.

For each generation and replicate, we calculated the Euclidean distance of each individual from the glacial refugium (corresponding to present-day Calabria in the simulation landscape; Figure S1). Based on the distribution of distances within each generation, we identified two main groups of interest: (i) core population, including individuals with distances ≤ 5th percentile; (ii) front population, including individuals with distances ≥ 95th percentile. This dynamic definition of core and front populations allowed their spatial position to shift over time consistently with the advancing expansion front. To quantify expansion dynamics, for each generation we calculated the mean realized load, separately for core and front populations, and the maximum distance from the refugium (i.e., the position of the expansion front) across the entire species range. This allowed us to relate population-specific realized load to the overall spatial progression of the expansion.

To quantify expansion dynamics at a fine temporal scale and focus on the population advancement independently of the overall population status, we defined spatial lag as the difference in maximum distance between two consecutive sampled generations. Similarly, the load lag was defined as the difference in mean realized load between consecutive generations. The same procedure was applied independently to the core population and the front population. To avoid spurious signals caused by local range contractions (e.g., loss of high-load front demes leading to an artificial decrease in mean load), we retained only observations with positive or null spatial lag. Each generation-to-generation interval was classified according to the magnitude of the spatial lag. Using the mean dispersal distance implemented in the simulations ($\sigma = 1.6$ map units) as a biologically meaningful threshold, we defined: (i) non-expanding phases where spatial lag $\leq 1.6$ (consistent with local dispersal); (ii) expanding phases, where spatial lag $> 1.6$ (indicative of net range expansion).

To test whether changes in realized load differed between expanding and non-expanding phases, we initially fitted linear mixed-effects models for each population (core and front) with realized load lag as response variable, phase (expanding vs non-expanding) as fixed effect, and replicate identity as a random intercept to account for non-independence of temporal observations within replicates. However, these models consistently resulted in singular fits (boundary estimates), with the among-replicate variance estimated at or near zero (min = 0.00, max = $1.39 \times 10^{-7}$), and the fixed-effect estimates did not differ from those of ordinary linear models. Therefore, we reported the results of the simpler linear models (Table S1). Under our a priori expectations, realized load lag for the front population was expected to be negative or near zero during non-expanding phases due to increased mixing and gene flow from the rear, and positive during expanding phases, consistent with founder effects and allele surfing at the expansion front.

To further test whether the magnitude of load change scaled with expansion speed, we fitted linear models relating realized load lag to spatial lag separately within expanding and non-expanding phases. These analyses were conducted independently for core and front populations. We expected a positive relationship between spatial lag and load lag during expanding phases, particularly at the expansion front, while no significant relationship was expected within the core or during non-expanding phases.

All the analytical steps described above were repeated and adapted for the additional set of simulations representing a faster expansion scenario. This complementary framework allowed us to characterize the dynamics of genetic load under accelerated environmental change and to directly compare them with the historical scenario.

### Supplementary figures

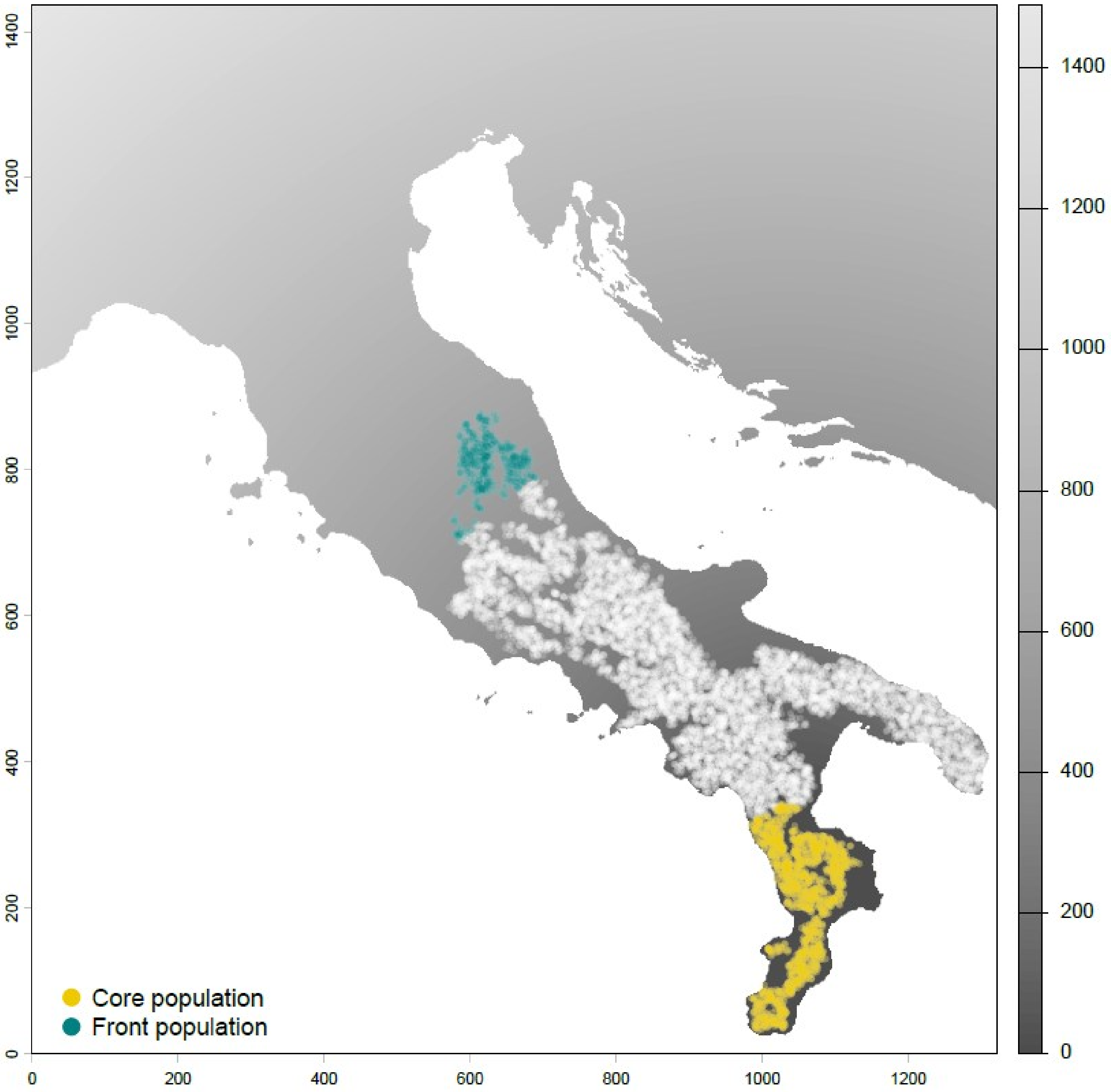


**Figure S1. Dynamic definition of core and front populations.** Spatial distribution of sampled individuals in a representative simulation replicate at 5,000 years before present. The map background represents the Euclidean distance from the glacial refugium (present-day Calabria), with a greyscale from dark to light indicating increasing distance. All sampled individuals are displayed, with front population individuals (≥ 95th percentile of distances from the refugium) shown in teal and core population individuals (≤ 5th percentile) shown in gold.

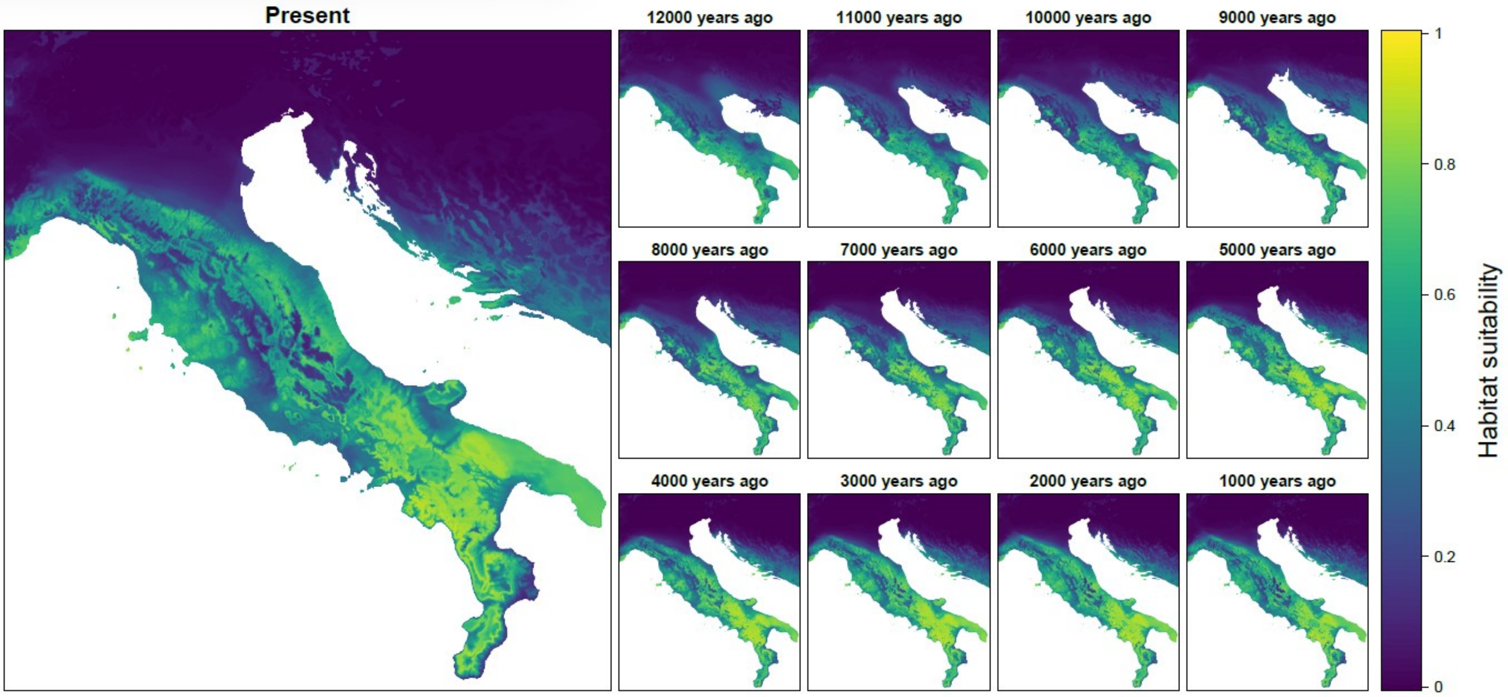


**Figure S2. Temporal dynamics of habitat suitability for *B. pachypus* during post-glacial range expansion.** The maps show the spatial distribution of habitat suitability from 12,000 years before present to the present, at successive time points corresponding to the landscape maps used in the simulations. Suitability values range from 0 (dark blue, unsuitable habitat) to 1 (yellow, highest suitability).

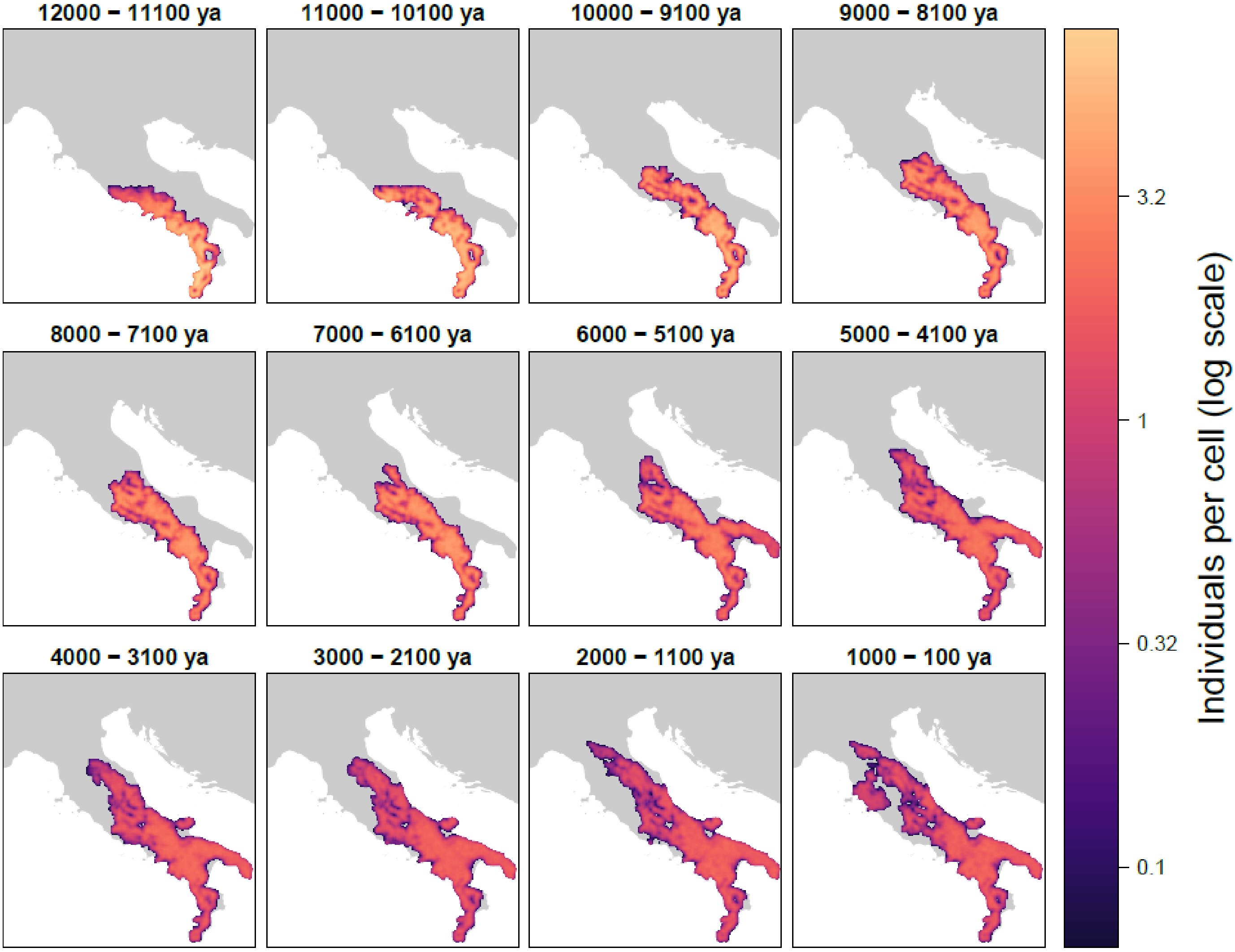


**Figure S3. Spatial distribution of the simulated individuals under the historical scenario.** Smoothed spatial density of simulated individuals across the Italian peninsula during 12 consecutive time windows, from 12,000-11,100 to 1,000-100 years before present. Each panel represents a time window, ordered chronologically from oldest to most recent. Individual counts were aggregated into spatial cells and normalized by the number of sampled generations within each time window. Density values were then smoothed using Gaussian spatial filter and $\log_{10}$ transformed to highlight spatial variation in population density.

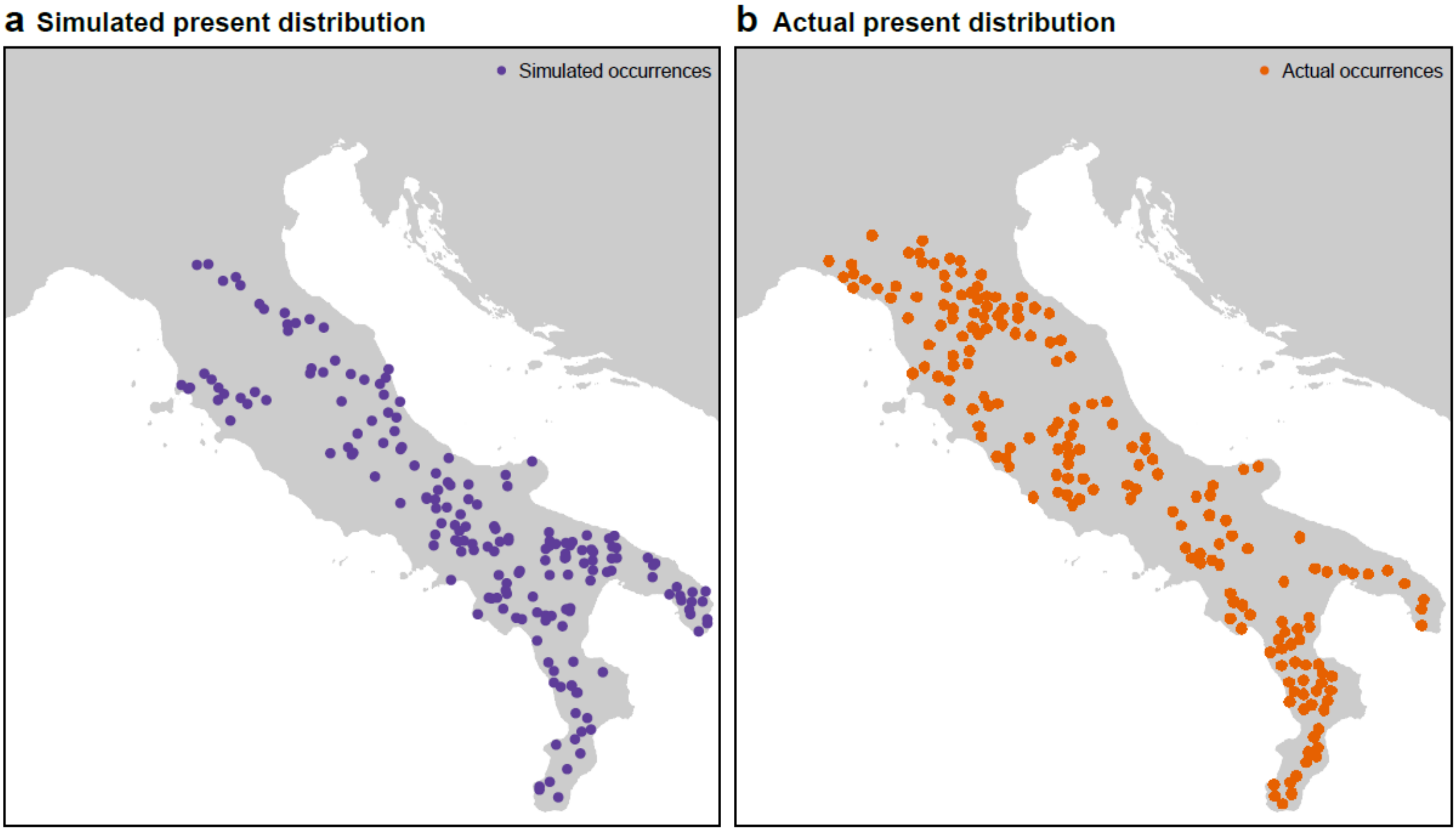


**Figure S4. Comparison between the distribution of simulated individuals at the end of the historical scenario and the present-day distribution of *B. pachypus*.** (a) Spatial distribution of simulated individuals (purple) at the present time in a representative simulation replicate under the historical scenario. (b) Geographic distribution of the occurrence records of *B. pachypus* (n = 182, orange) from one of the datasets used to fit the species distribution model described in the main text and further detailed in the Supplementary Methods. To allow a direct comparison, the same number of individual as in panel (b) was randomly sampled from those available at the present time. In both panels, the grey background represents emerged land in the present-day landscape map used in the simulations.

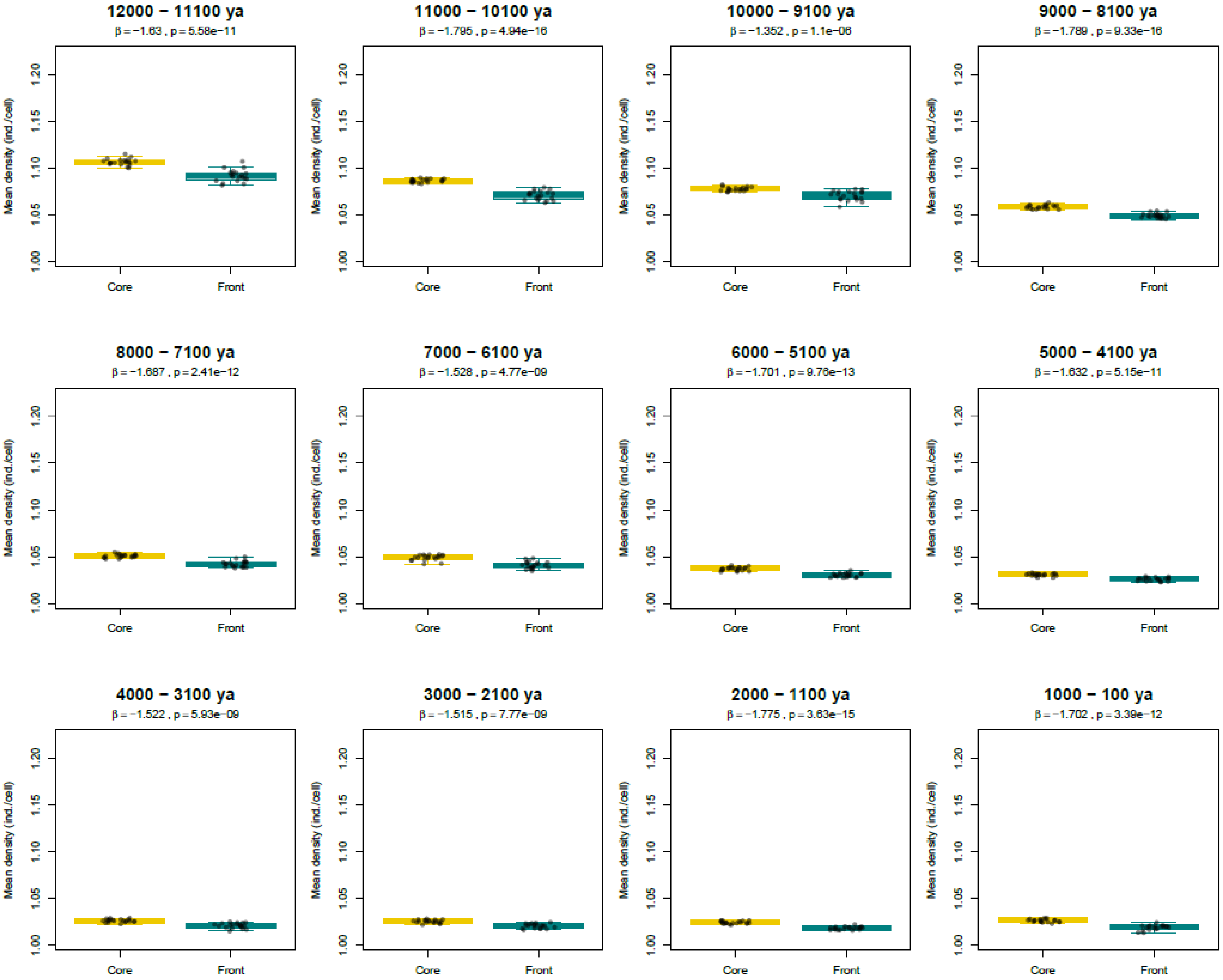


**Figure S5. Temporal variation in population density between core and front populations under the historical scenario.** Boxplots showing mean population density (individuals per cell) calculated from sampled individuals assigned to core (gold) and front (teal) populations across 12 consecutive time windows, from 12,000-11,100 to 1,000-100 years before present. Each panel represents a time window, ordered from oldest to most recent. Boxplots summarize the distribution of replicate-level mean density values, with individual simulation replicates shown as black points. For each time window, the difference between front and core populations was assessed using a linear model with the z-scaled density as response variable, and the estimated coefficient ($\beta$) and corresponding p-value reported above the panel.

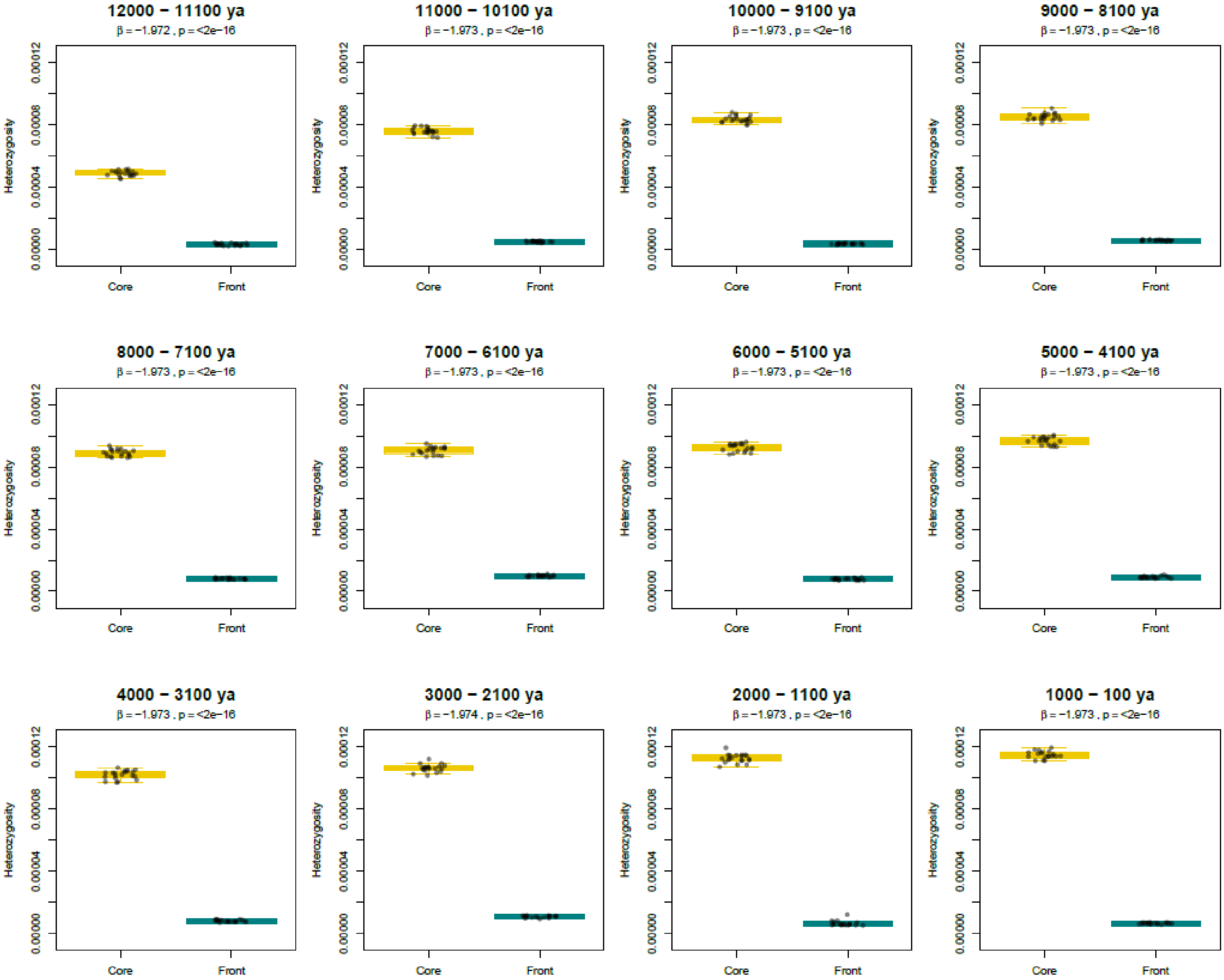


**Figure S6. Temporal variation in heterozygosity between core and front populations under the historical scenario.** Boxplots showing mean heterozygosity calculated from sampled individuals assigned to core (gold) and front (teal) populations across 12 consecutive time windows, from 12,000-11,100 to 1,000-100 years before present. Each panel represents a time window, ordered from oldest to most recent. Boxplots summarize the distribution of replicate-level mean heterozygosity values, with individual simulation replicates shown as black points. For each time window, the difference between front and core populations was assessed using a linear model with the z-scaled heterozygosity as response variable, and the estimated coefficient ($\beta$) and corresponding p-value reported above the panel.

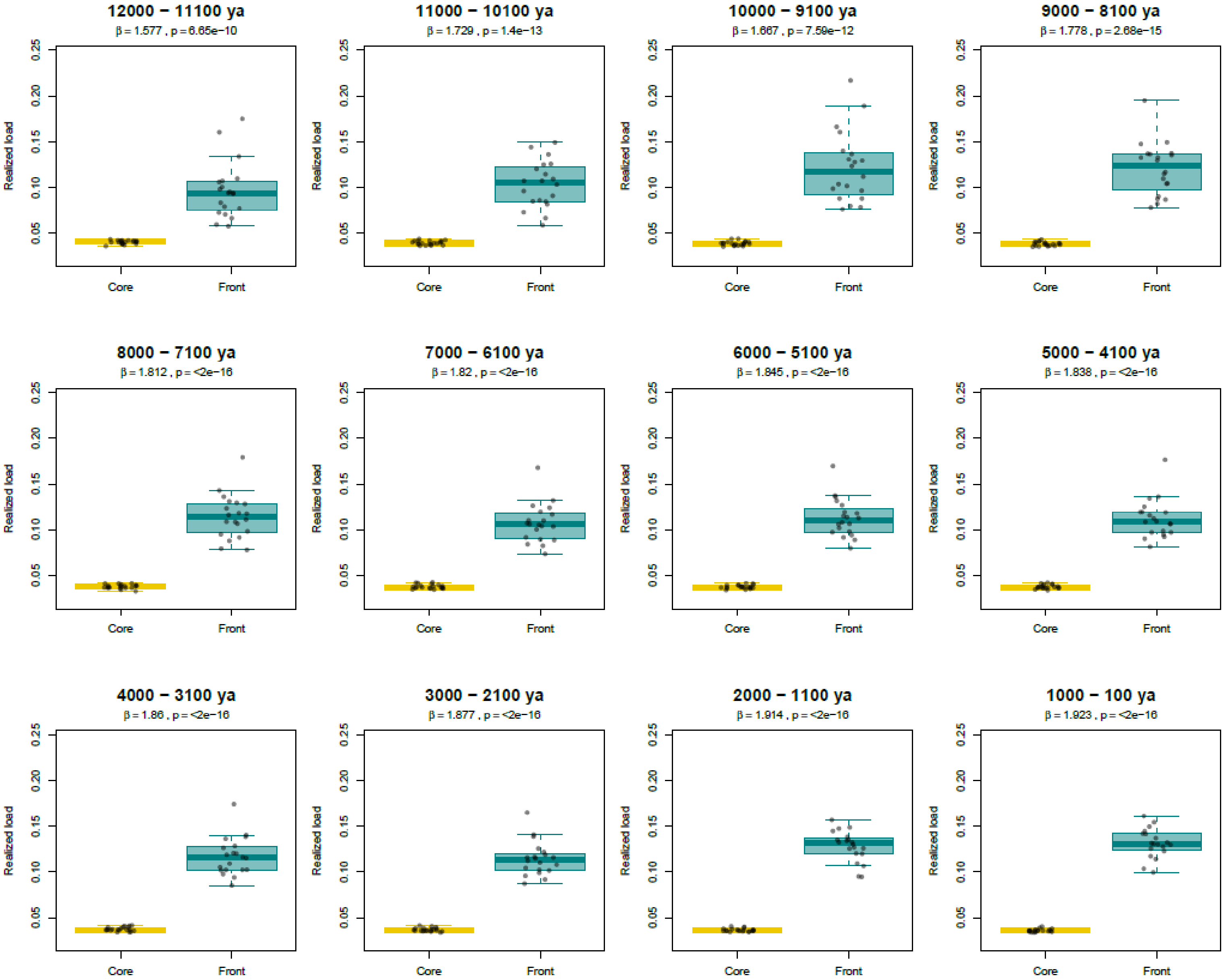


**Figure S7. Temporal variation in realized load between core and front populations under the historical scenario.** Boxplots showing mean realized load calculated from sampled individuals assigned to core (gold) and front (teal) populations across 12 consecutive time windows, from 12,000-11,100 to 1,000-100 years before present. Each panel represents a time window, ordered from oldest to most recent. Boxplots summarize the distribution of replicate-level mean realized load values, with individual simulation replicates shown as black points. For each time window, the difference between front and core populations was assessed using a linear model with the z-scaled mean realized load as response variable, and the estimated coefficient ($\beta$) and corresponding p-value reported above the panel.

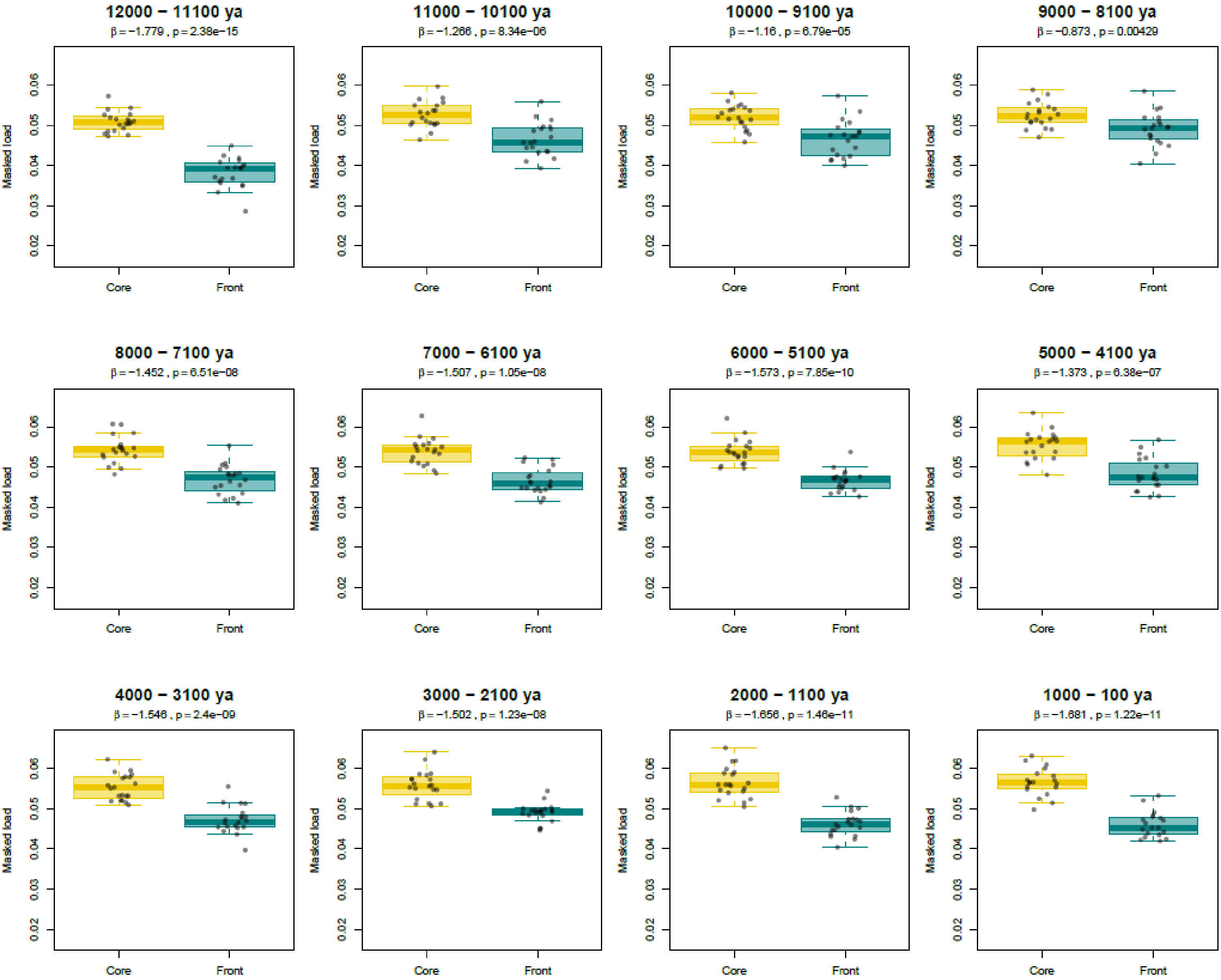


**Figure S8. Temporal variation in masked load between core and front populations under the historical scenario.** Boxplots showing mean masked load calculated from sampled individuals assigned to core (gold) and front (teal) populations across 12 consecutive time windows, from 12,000-11,100 to 1,000-100 years before present. Each panel represents a time window, ordered from oldest to most recent. Boxplots summarize the distribution of replicate-level mean masked load values, with individual simulation replicates shown as black points. For each time window, the difference between front and core populations was assessed using a linear model with the z-scaled mean masked load as response variable, and the estimated coefficient ($\beta$) and corresponding p-value reported above the panel.

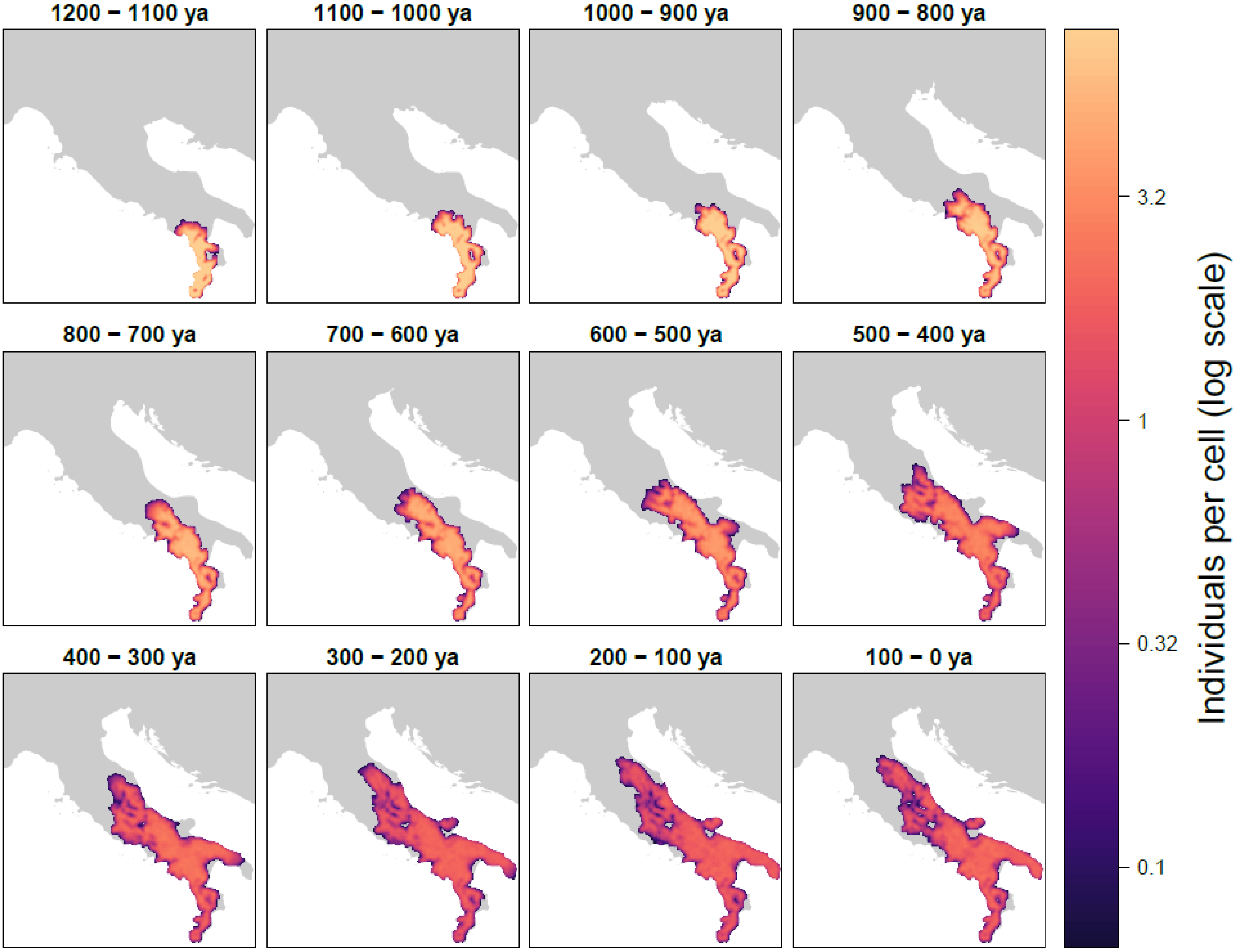


**Figure S9. Spatial distribution of the simulated individuals under the accelerated scenario.** Smoothed spatial density of simulated individuals across the Italian peninsula during 12 consecutive time windows, from 1,200-1,100 to 1,00-10 years before present in the accelerated expansion simulation, corresponding to the same sequence of habitat suitability map time points to represent the historical scenario. Each panel represents a time window, ordered chronologically from oldest to most recent. Individual counts were aggregated into spatial cells and normalized by the number of sampled generations within each time window. Density values were then smoothed using Gaussian spatial filter and $\log_{10}$ transformed to highlight spatial variation in population density.

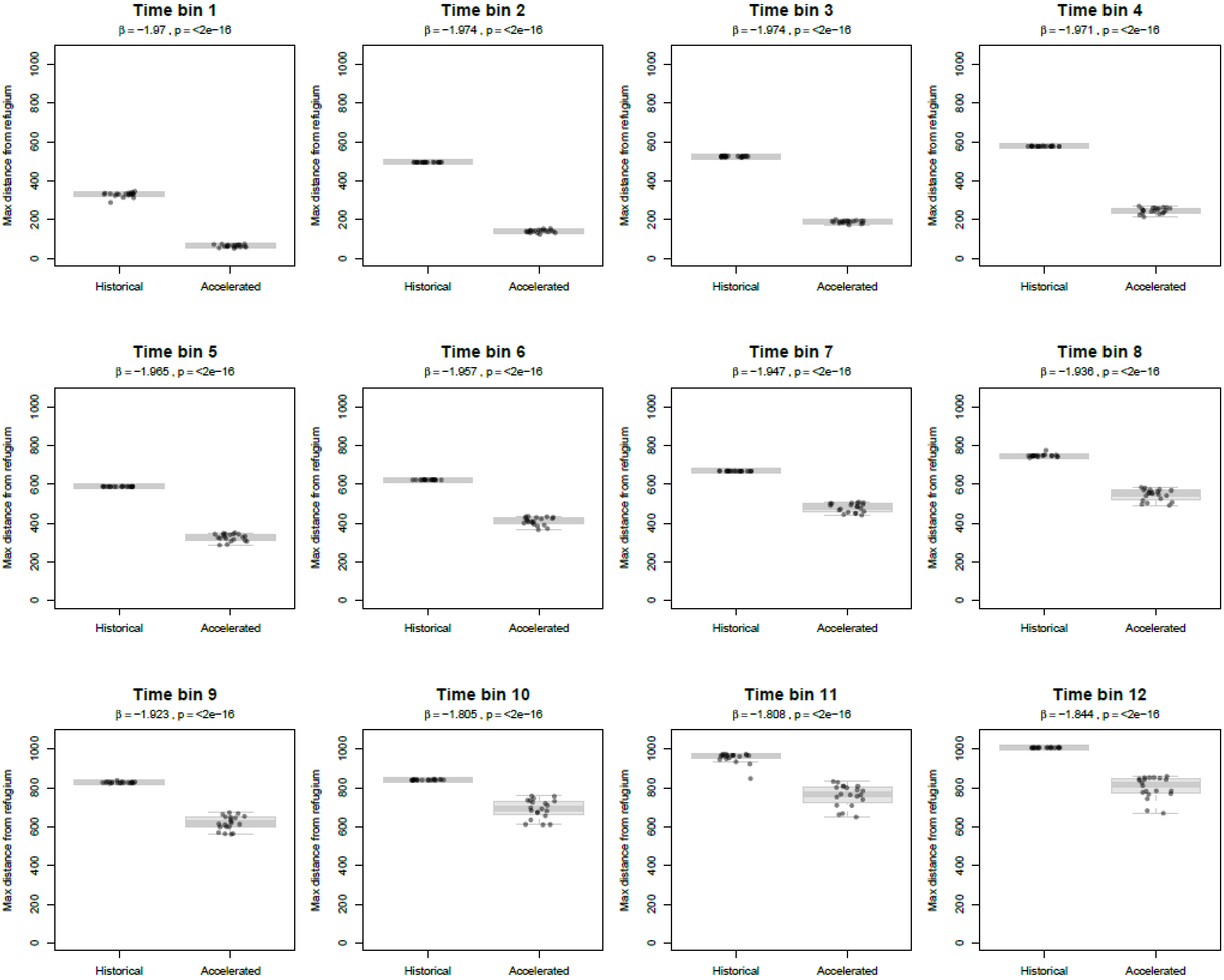


**Figure S10. Comparison of maximum range expansion between the historical and the accelerated scenario.** Boxplots showing the maximum distance reached from the glacial refugium by the simulated populations in each replicate under the historical and the accelerated scenario. Distances are compared across 12 corresponding time bins, matched according to their chronological position in the respective simulation scenario. Each panel represents one matched time bin, ordered from oldest to most recent. Individual replicates are shown as black points. For each time bin, difference in maximum distance between scenarios was assessed using a linear model with z-scaled distance as response variable, and the estimated coefficient ($\beta$) and corresponding p-value are reported above the panel.

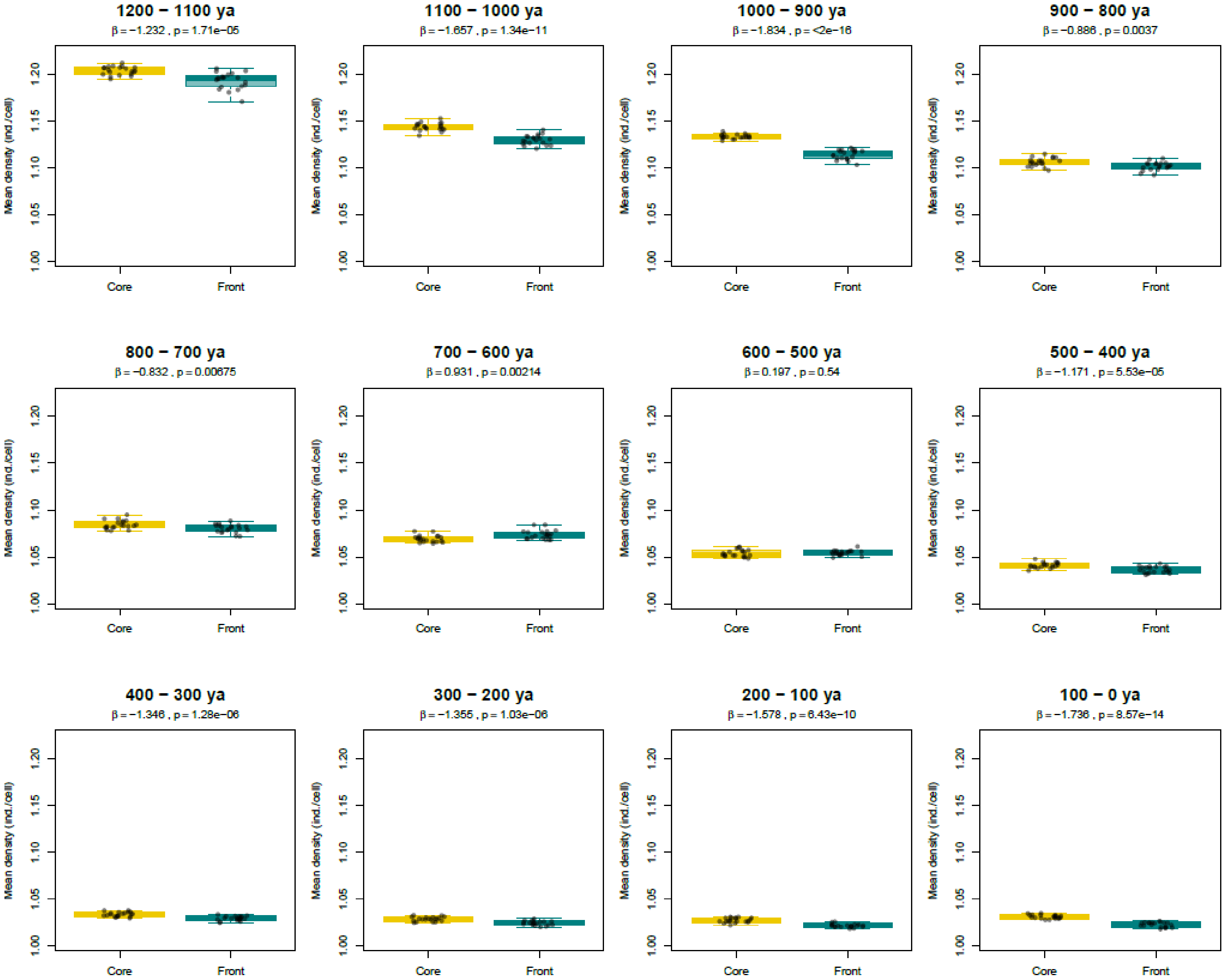


**Figure S11. Temporal variation in population density between core and front populations under the accelerated scenario.** Boxplots showing mean population density (individuals per cell) calculated from sampled individuals assigned to core (gold) and front (teal) populations across 12 consecutive time windows, from 1,200-1,110 to 100-100 years before present. Each panel represents a time window, ordered from oldest to most recent. Boxplots summarize the distribution of replicate-level mean density values, with individual simulation replicates shown as black points. For each time window, the difference between front and core populations was assessed using a linear model with the z-scaled density as response variable, and the estimated coefficient ($\beta$) and corresponding p-value reported above the panel.

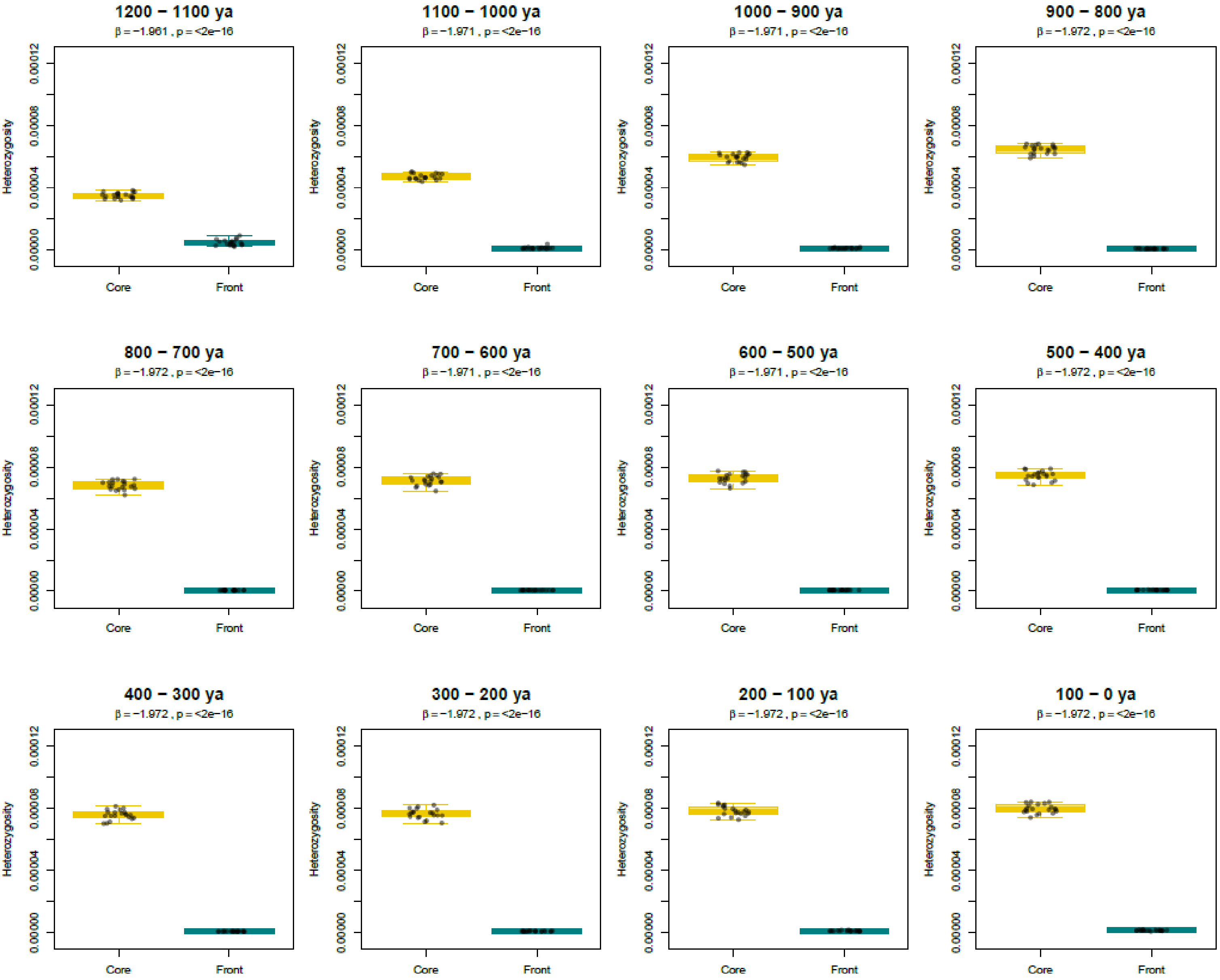


**Figure S12. Temporal variation in heterozygosity between core and front populations under the accelerated scenario.** Boxplots showing mean heterozygosity calculated from sampled individuals assigned to core (gold) and front (teal) populations across 12 consecutive time windows, from 1,200-1,110 to 100-10 years before present. Each panel represents a time window, ordered from oldest to most recent. Boxplots summarize the distribution of replicate-level mean heterozygosity values, with individual simulation replicates shown as black points. For each time window, the difference between front and core populations was assessed using a linear model with the z-scaled heterozygosity as response variable, and the estimated coefficient ($\beta$) and corresponding p-value reported above the panel.

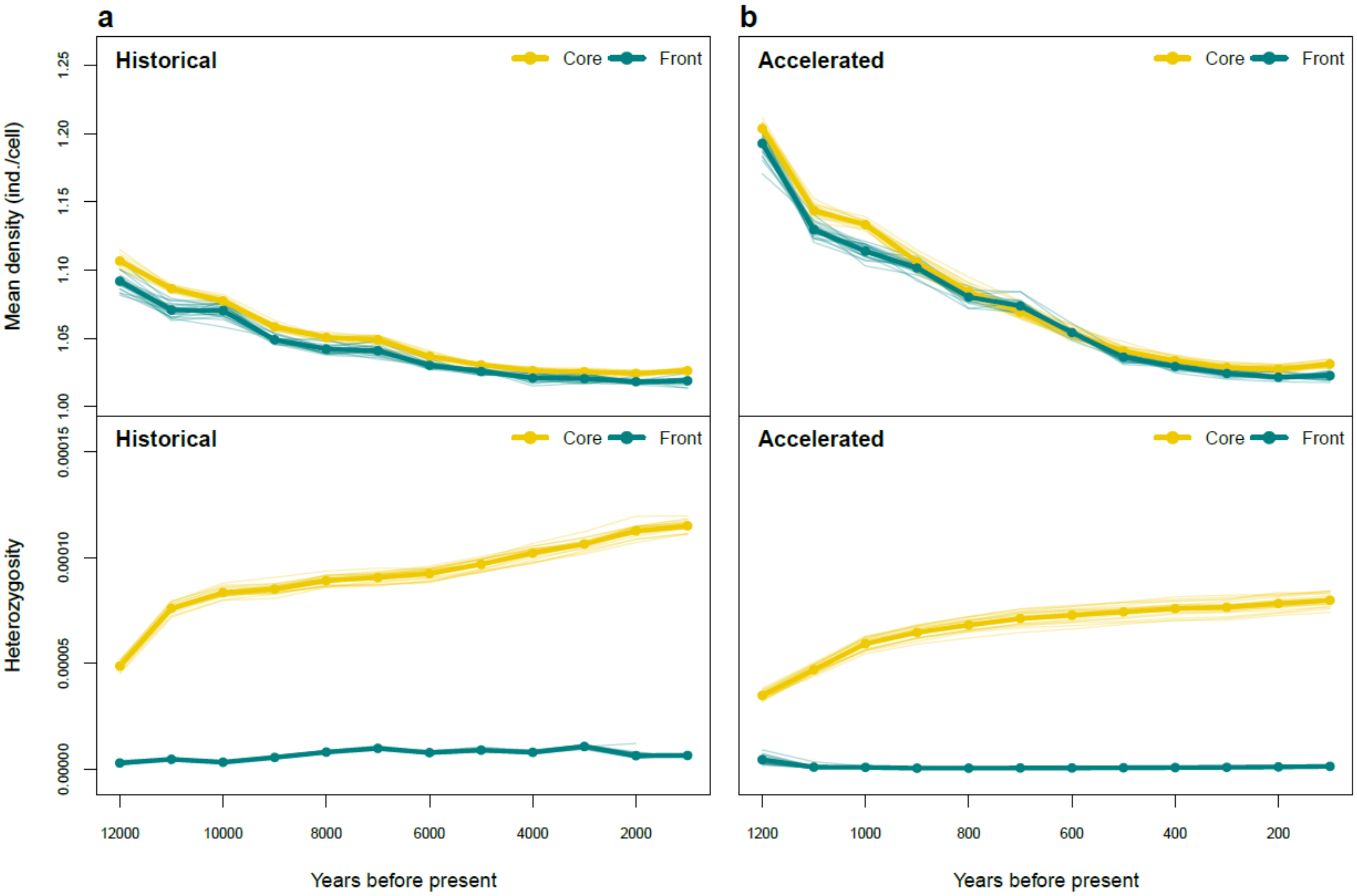


**Figure S13. Temporal trajectories of population density and heterozygosity under the historical and the accelerated scenarios.** Lines show changes in core (gold) and front (teal) populations over time. Panel (a) shows the historical scenario, with mean population density in the upper plot and heterozygosity in the lower plot. Panel (b) shows the corresponding trajectories for the accelerated scenario. The slight decline in density over time in both groups reflects the changes in habitat suitability and the expansion process: as more suitable areas become available, the population grows and redistributes over a larger number of cells, reducing the number of individuals per occupied cell. This decline does not translate into reduced genetic diversity: heterozygosity increased over time in core populations, while it remained consistently low at the front.

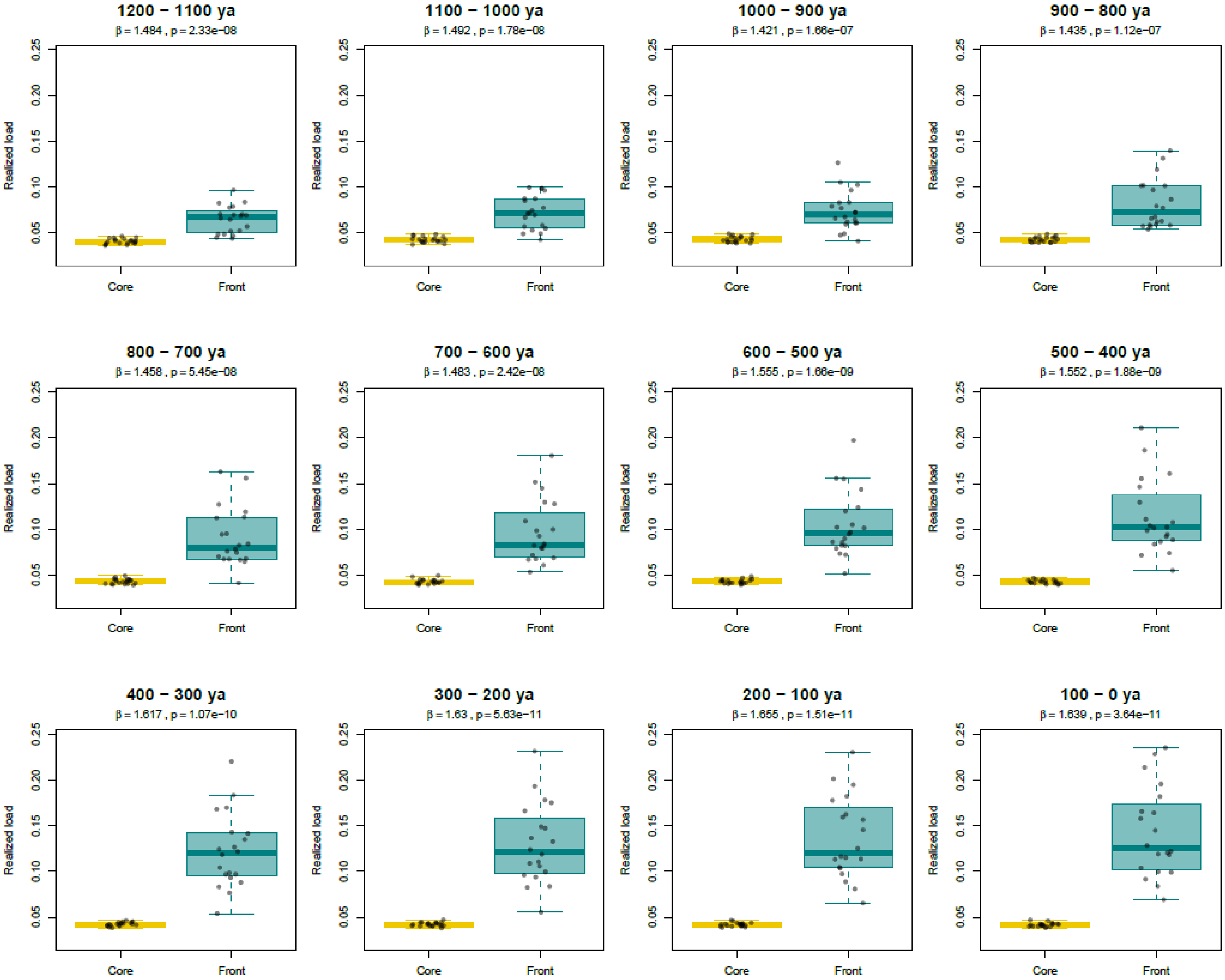


**Figure S14. Temporal variation in realized load between core and front populations under the accelerated scenario.** Boxplots showing mean realized load calculated from sampled individuals assigned to core (gold) and front (teal) populations across 12 consecutive time windows, from 1,200-1,110 to 100-10 years before present. Each panel represents a time window, ordered from oldest to most recent. Boxplots summarize the distribution of replicate-level mean realized load values, with individual simulation replicates shown as black points. For each time window, the difference between front and core populations was assessed using a linear model with the z-scaled mean realized load as response variable, and the estimated coefficient ($\beta$) and corresponding p-value reported above the panel.

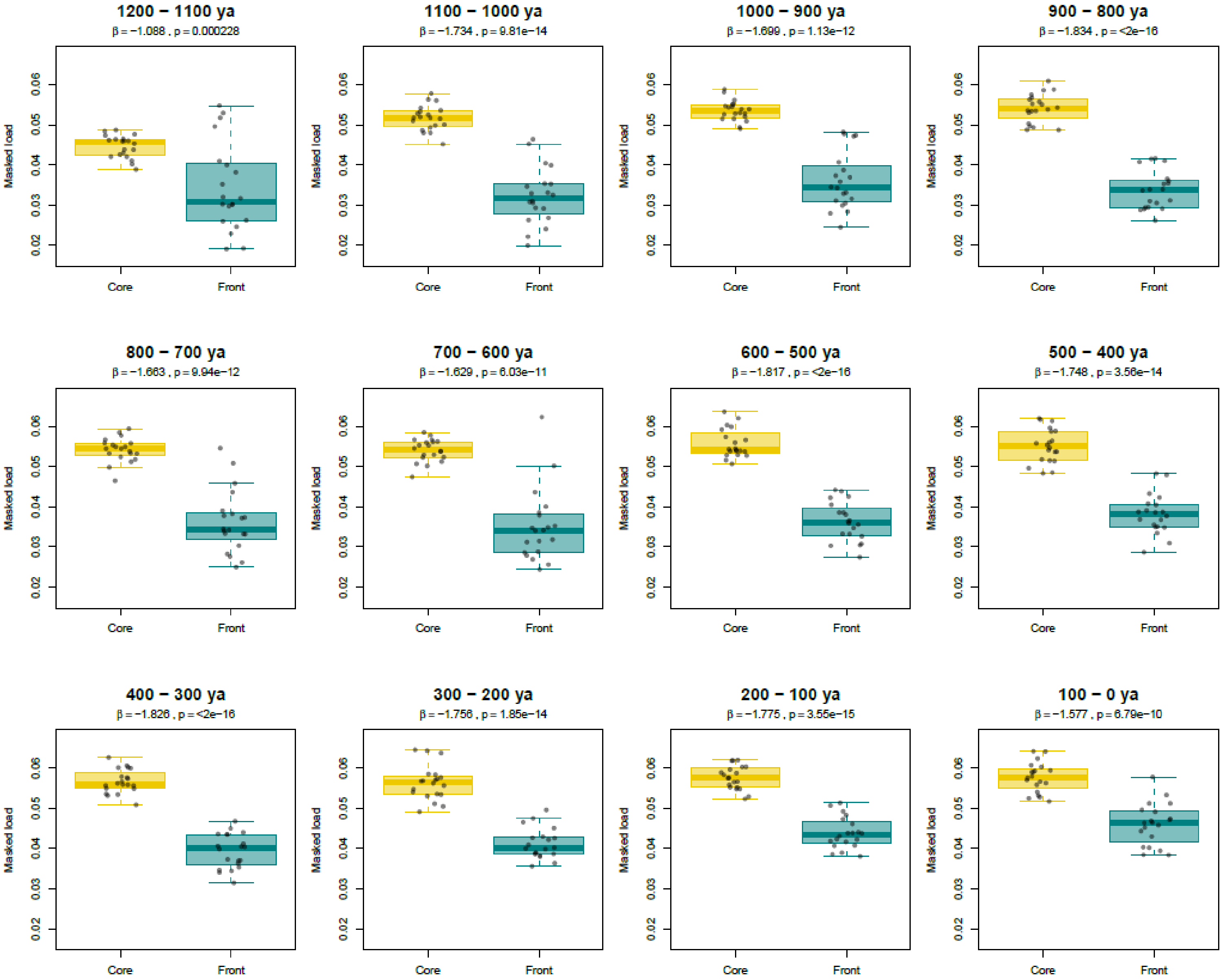


**Figure S15. Temporal variation in masked load between core and front populations under the accelerated scenario.** Boxplots showing mean masked load calculated from sampled individuals assigned to core (gold) and front (teal) populations across 12 consecutive time windows, from 1,200-1,110 to 100-10 years before present. Each panel represents a time window, ordered from oldest to most recent. Boxplots summarize the distribution of replicate-level mean masked load values, with individual simulation replicates shown as black points. For each time window, the difference between front and core populations was assessed using a linear model with the z-scaled mean masked load as response variable, and the estimated coefficient ($\beta$) and corresponding p-value reported above the panel.

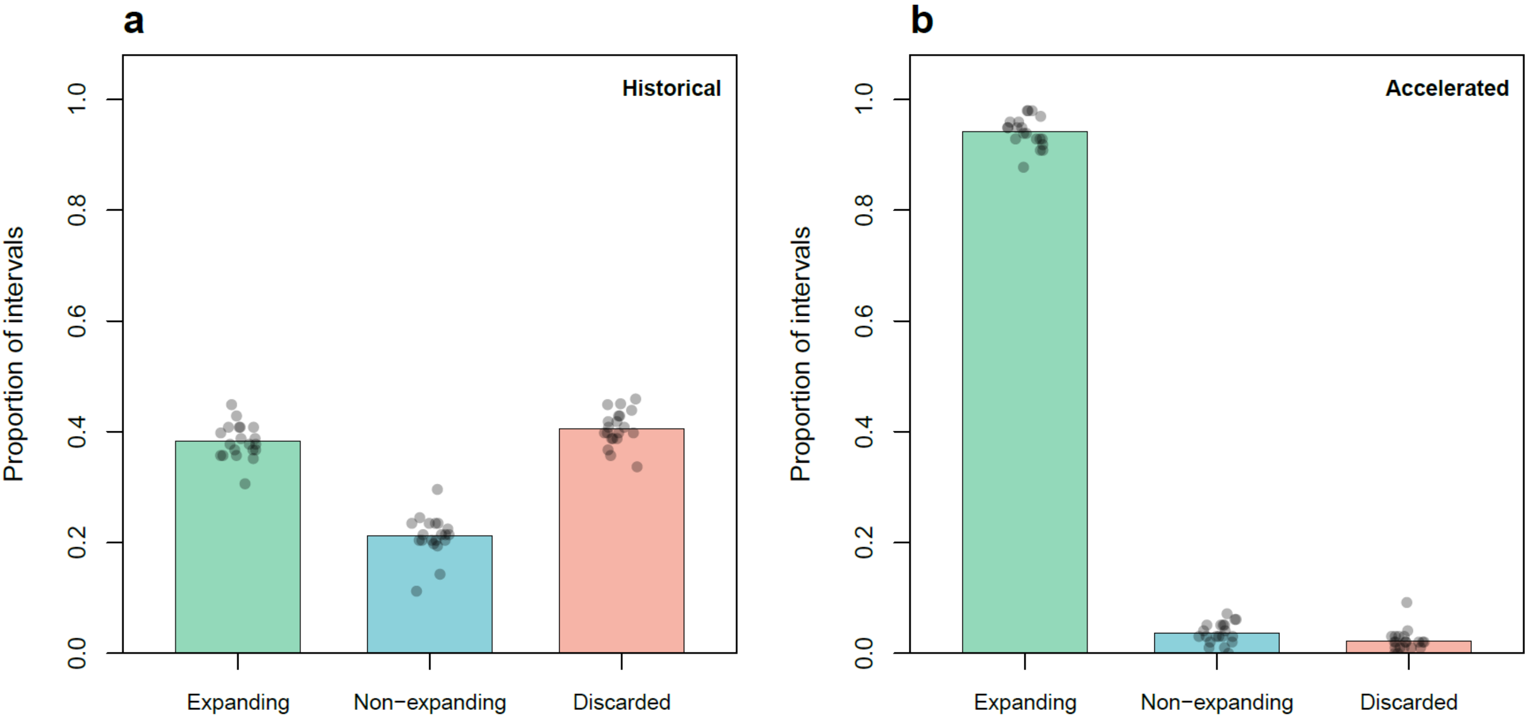



**Figure S16. Proportions of classified intervals under the historical and accelerated scenario.** The plots show the global proportion of sampling intervals classified as expanding (light green) or non-expanding (light blue) phases or discarded before the statistical analysis (representing contraction phases; in light red), for the historical (a) and accelerated (b) scenario. Bars show the mean proportion across replicates, and points show the values of individual replicates.

### Supplementary tables

**Table S1.** Estimated coefficients for the linear model fitted to investigate differences in the increase of realized load between expanding and non-expanding phases in the core and front populations. The table reports the estimated model value (estimate), standard error (SE), t-score, and p-values. The estimate of phase is expressed for the expanding phase (ep).

| **Differences in realized load lag between phases** | | | | |
|---|---|---|---|---|
| **Historical scenario** | | | | |
| *Core population model* | | | | |
| **Term** | **Estimate** | **SE** | **t value** | **p value** |
| **Intercept** | -0.0000432 | 0.0000748 | -0.578 | 0.563 |
| **Phase: ep** | -0.0000189 | 0.0000932 | -0.203 | 0.840 |
| *Front population model* | | | | |
| **Term** | **Estimate** | **SE** | **t value** | **p value** |
| **Intercept** | -0.0013843 | 0.0003539 | -3.911 | <0.001 |
| **Phase: ep** | 0.0039063 | 0.0004411 | 8.857 | <0.001 |
| **Accelerated scenario** | | | | |
| *Core population model* | | | | |
| **Term** | **Estimate** | **SE** | **t value** | **p value** |
| **Intercept** | -0.0000660 | 0.0001187 | -0.556 | 0.578 |
| **Phase: ep** | 0.0000602 | 0.0001210 | 0.497 | 0.619 |
| *Front population model* | | | | |
| **Term** | **Estimate** | **SE** | **t value** | **p value** |
| **Intercept** | 0.0007275 | 0.0003974 | 1.831 | 0.067 |
| **Phase: ep** | -0.0000275 | 0.0004050 | -0.068 | 0.946 |

**Table S2.** Predicted mean realized load lag (95% confidence interval) in non-expanding and expanding phases for core and front populations under the historical and accelerated scenarios, derived from the results of the linear models reported in Table S1. Intervals not including zero indicate a directional change in mean realized load during the specific phase (negative: decrease; positive: increase).

| Scenario | Population | Phase | Mean lag | Lower 95% CI | Upper 95% CI |
|---|---|---|---|---|---|
| Historical | Core | Non-expanding | $-4.32 \times 10^{-5}$ | $-1.90 \times 10^{-4}$ | $1.03 \times 10^{-4}$ |
| Historical | Core | Expanding | $-6.21 \times 10^{-5}$ | $-1.71 \times 10^{-4}$ | $4.70 \times 10^{-5}$ |
| Historical | Front | Non-expanding | $-1.38 \times 10^{-3}$ | $-2.08 \times 10^{-3}$ | $-6.90 \times 10^{-4}$ |
| Historical | Front | Expanding | $2.52 \times 10^{-3}$ | $2.01 \times 10^{-3}$ | $3.04 \times 10^{-3}$ |
| Accelerated | Core | Non-expanding | $-6.60 \times 10^{-5}$ | $-2.99 \times 10^{-4}$ | $1.67 \times 10^{-4}$ |
| Accelerated | Core | Expanding | $-5.82 \times 10^{-6}$ | $-5.15 \times 10^{-5}$ | $3.99 \times 10^{-5}$ |
| Accelerated | Front | Non-expanding | $7.28 \times 10^{-4}$ | $-5.19 \times 10^{-5}$ | $1.51 \times 10^{-3}$ |
| Accelerated | Front | Expanding | $7.00 \times 10^{-4}$ | $5.47 \times 10^{-4}$ | $8.53 \times 10^{-4}$ |

**Table S3.** Estimated coefficients for the linear model fitted to investigate the effect of the magnitude of the expansion on the realized load lag during expanding phases in the core and front populations. The table reports the estimated model value (estimate), standard error (SE), t-score, and p-values. The estimate of phase is expressed for the expanding phase (ep).

| **Spatial lags and realized load lags – Expanding phases** | | | | |
|---|---|---|---|---|
| **Historical scenario** | | | | |
| *Core population model* | | | | |
| **Term** | **Estimate** | **SE** | **t value** | **p value** |
| **Intercept** | -0.0000574 | 0.0000736 | -0.779 | 0.436 |
| **Spatial lag** | -0.0000003 | 0.0000029 | -0.100 | 0.920 |
| *Front population model* | | | | |
| **Term** | **Estimate** | **SE** | **t value** | **p value** |
| **Intercept** | -0.0009171 | 0.0003513 | -2.611 | 0.009 |
| **Spatial lag** | 0.0002092 | 0.00001373 | 15.237 | <0.001 |
| **Accelerated scenario** | | | | |
| *Core population model* | | | | |
| **Term** | **Estimate** | **SE** | **t value** | **p value** |
| **Intercept** | 0.0000138 | 0.0000678 | 0.203 | 0.839 |
| **Spatial lag** | -0.0000027 | 0.0000088 | -0.308 | 0.758 |
| *Front population model* | | | | |
| **Term** | **Estimate** | **SE** | **t value** | **p value** |
| **Intercept** | 0.0009293 | 0.0002299 | 4.043 | <0.001 |
| **Spatial lag** | -0.0000316 | 0.0000298 | -1.061 | 0.289 |

**Table S4.** Estimated coefficients for the linear model fitted to investigate the effect of the magnitude of the expansion on the realized load lag during non-expanding phases in the core and front populations. The table reports the estimated model value (estimate), standard error (SE), t-score, and p-values. The estimate of phase is expressed for the expanding phase (ep).

| **Spatial lags and realized load lags – Non-expanding phases** | | | | |
| --- | --- | --- | --- | --- |
| **Historical scenario** | | | | |
| *Core population model* | | | | |
| **Term** | **Estimate** | **SE** | **t value** | **p value** |
| **Intercept** | -0.0000357 | 0.0001283 | -0.279 | 0.781 |
| **Spatial lag** | -0.0000106 | 0.0001487 | -0.071 | 0.943 |
| *Front population model* | | | | |
| **Term** | **Estimate** | **SE** | **t value** | **p value** |
| **Intercept** | -0.0010336 | 0.0003575 | -2.891 | 0.004 |
| **Spatial lag** | -0.0004940 | 0.0004144 | -1.192 | 0.234 |
| **Accelerated scenario** | | | | |
| *Core population model* | | | | |
| **Term** | **Estimate** | **SE** | **t value** | **p value** |
| **Intercept** | 0.0002688 | 0.0002516 | 1.070 | 0.288 |
| **Spatial lag** | -0.0004064 | 0.0002593 | -1.567 | 0.122 |
| *Front population model* | | | | |
| **Term** | **Estimate** | **SE** | **t value** | **p value** |
| **Intercept** | 0.0009022 | 0.0005734 | 1.574 | 0.121 |
| **Spatial lag** | -0.0002120 | 0.0005920 | -0.358 | 0.721 |
